# Reward-referenced navigational encoding in the mouse subiculum supports adaptive behavior

**DOI:** 10.64898/2026.12.15.774330

**Authors:** L.K. Wilmerding, A. Bhatia, Z. Malone, C. Grienberger

## Abstract

Successful behavior requires animals to flexibly adapt to changes in their environment, such as a shift in the location of reward. Such shifts reorganize hippocampal CA1 place cells, with implications for future behavioral and memory performance. The subiculum is one of the principal output regions of the hippocampus and receives a mixture of track-referenced and reward-referenced spatial representations from CA1. However, whether the subiculum simply relays or transforms this information, and whether its representations reflect individual differences in how animals adapt to a new goal, is unknown. We used head-fixed Neuropixels recordings to examine the single-unit and population-level representations in the subiculum and CA1 before and after mice experienced an uncued shift in reward location on an otherwise familiar linear track. In mice that adapted successfully, many subicular units shifted their fields with the reward, and the learned task structure generalized to the new goal location. In mice that adapted poorly, many subicular units lost their spatial tuning, and the remaining code stayed largely anchored to the track. Compared to CA1, the subiculum preserved spatial tuning across the shift in a larger fraction of units and decoded position more accurately, suggesting that it strengthens the reward-relative information it receives. Notably, the consistency of subicular population dynamics prior to the shift predicted how well each animal would adapt. Together, our findings suggest that the subiculum’s capacity to generalize hippocampal representations across changing goals may support adaptive behavior, offering a neural measure of future flexibility.

**Significance Statement:** Animals differ in how quickly they adapt when a goal changes, but the neural basis of these individual differences is poorly understood. We recorded from the subiculum, one of the principal output regions of the hippocampus, as mice adapted to an unexpected shift in reward location on a familiar track. In mice that adapted well, subicular spatial representations shifted with the reward and generalized the learned task structure to the new goal; in mice that adapted poorly, many subicular neurons lost their spatial tuning. Moreover, the regularity of subicular population activity before the shift predicted how well each animal would adapt. These findings link the organization of hippocampal output to individual differences in behavioral flexibility.

## Introduction

Animals must flexibly adapt their behavior when the location of a goal changes. The hippocampus supports such flexibility by forming map-like representations of space (O’Keefe & Dostrovsky, 1971; O’Keefe & Nadel, 1978) that are biased toward behaviorally relevant locations such as rewards (Dupret et al., 2010; Grienberger & Magee, 2022; Hollup et al., 2001; Kaufman et al., 2020; Krishnan et al., 2022; Mamad et al., 2017). When rewards are moved, CA1 place cells reorganize, and the extent of this reorganization predicts subsequent memory performance (Dupret et al., 2010). Recent work shows that CA1 holds track- and reward-referenced maps in parallel: when a reward is relocated within an unchanged environment, some CA1 place cells remain anchored to the track, whereas others shift their fields to maintain a fixed position relative to the reward (Qian et al., 2025; Sosa et al., 2025). Because hippocampal activity can directly bias the animals’ behavior (Robinson et al., 2020), the balance between these maps could shape how quickly behavior is updated. Yet it is not known whether differences in individual adaptability to goal updates are reflected in how hippocampal output regions represent track- and reward-referenced information.

For hippocampal maps to guide behavior, their content must be conveyed to action-selection circuits, and the subiculum, a principal output region of the dorsal hippocampus (Witter, 2006), projects to a wide range of cortical and subcortical targets (Bienkowski et al., 2018; Cembrowski et al., 2018; Matsumoto et al., 2019). Compared with CA1 place cells, subicular neurons fire at higher rates, are more broadly tuned, and conjunctively encode position, speed, head direction, and environmental boundaries, yet position can still be robustly decoded from their population activity (Kitanishi et al., 2021; Ledergerber et al., 2021; Lever et al., 2009; Olson et al., 2017). The subiculum is therefore positioned not only to relay CA1 activity but to transform it, for example by combining spatial and task-related signals into a schematized representation of the environment (Lee et al., 2018; Olson et al., 2021; Place et al., 2026). Indeed, the subiculum is known to carry goal-related signals (Gauthier & Tank, 2018), and *in vivo* whole-cell recordings show that subicular pyramidal neurons generate plateau potentials (i.e., large-amplitude, dendritically initiated regenerative events) that cluster near reward and rearrange when the reward is relocated (Bhatia et al., 2026). Consistent with a role beyond relaying CA1 activity, subicular activity has been described as a predictive map that integrates experience over longer timescales than CA1 (Bennett et al., 2026; Poulter et al., 2020), and disrupting the subiculum or its outputs impairs spatial working memory (Cembrowski et al., 2018; Hampson & Deadwyler, 2003; Yanakieva et al., 2024). Together, these findings raise a central question: does the subiculum relay CA1’s mixture of track- and reward-referenced maps, or does it reshape this information toward the current goal in a way that relates to how well individual animals adapt?

Here, we used Neuropixels probes to record populations of subicular and CA1 units, while head-fixed mice performed a spatial task in which the rewarded location was suddenly moved by half the track length on an otherwise familiar track. All mice performed well when collecting reward at the original location, but they differed markedly in how quickly they redirected their licking to the new location, allowing us to relate subicular coding to individual differences in adaptation. In mice that adapted well, many subicular units shifted their firing fields with the reward, producing a population code anchored to the goal rather than to the track; in mice that adapted poorly, this reward-relative coding was weak. Finally, the structure of subicular population activity before the shift, that is, how consistently the population followed the same trajectory on each lap, predicted how well each animal adapted afterward. Together, these results suggest that the subiculum does not simply relay CA1 spatial maps but expresses a goal-referenced population code whose organization is linked to individual differences in behavioral flexibility.

## Materials and Methods

### Subjects

All procedures were approved by the Institutional Animal Care and Use Committee at Brandeis University (protocol #22022 and 25001). A total of 17 mice (N = 9 male, 8 female) were used in the study. 2 mice were recorded in CA1 only; 5 in subiculum only; and the remaining 10 in both regions. Mice were C57Bl/6 background and either wildtype or positive for pOxr1-Cre and Ai32. They were aged 7-18 weeks (median 11 weeks) at the time of head bar surgery. Subjects were group-housed until the time of surgery, at which point they were singly housed to avoid damage to the head bar implants. Mice were housed on a reversed 12-hr dark/12-hr light cycle to increase activity during experimental periods.

### Surgery

Subjects were implanted with a titanium head bar to enable acute extracellular recordings with silicon probes. Briefly, anesthesia was induced with 5% isoflurane at a 500 mL/min flow rate using a SomnoSuite system (Kent Scientific). Thereafter, a steady anesthetic depth was maintained at 1.8-2.4% isoflurane at a 100 mL/min flow rate. Anesthetized animals were placed in a stereotaxic frame and secured with ear bars. Optical ointment protected their eyes during the procedure, and a heating pad maintained body temperature. The scalp was cleaned with ethanol and betadine solutions, then an incision was made over the skull. The skull was cleaned, leveled, and marked bilaterally for subsequent craniotomy with the following coordinates: CA1 (AP from bregma: -2.00 mm; ML from midline: +/- 1.90 mm) and subiculum (AP: -3.00 mm; ML: +/- 2.25 mm). The skull was stabilized with two rounds of superglue (Loctite 495) to increase recording stability. A titanium head bar with a square central well (Max Planck Florida Institute) was secured to the top of the skull with dental cement (Ortho-Jet; Lang Dental). Care was taken to seal the inside edges of the implant with cement to electrically isolate the recording well. Kwik-cast silicone sealant (World Precision Instruments) was used to fill the center of the well, and a final thin layer of dental cement covered it to protect the skull during training. Post-operative care included one subcutaneous injection of extended-release buprenorphine (Ethiqa) or subcutaneous injection of meloxicam after surgery and for the following two days.

After the animals acquired the behavior task, they underwent a second surgery using the same anesthetic and stereotaxic techniques. During this surgery, a roughly 1.3 mm craniotomy was made with a dental drill over the right hemisphere centered on the previously marked CA1 and subiculum coordinates. Dura was left intact, and isotonic saline was perfused over the cortical surface. The head bar well was then filled with fresh Kwik-cast. Post-operative care was applied as described above. The reward shift experiment was only performed if online readouts after probe insertion confirmed accurate targeting of the subiculum or CA1 and a high unit yield. If targeting or unit yield was insufficient, a second craniotomy was opened over CA1 and the subiculum in the left hemisphere, following the same procedure as described above, and bone wax was applied to the first craniotomy. On recording days, the Kwik-cast plug in the head bar well was removed with forceps. 1x Phosphate-buffered saline (PBS) was perfused into the well. A silver-chloride wire was inserted into the head bar well and grounded to the common ground to act as an external reference for the probe.

### Behavior

Mice were trained to run head-fixed on a custom-made 185 cm fabric treadmill belt (McMaster-Carr). During training, the mice ran on a blank belt on all but one day. On the final training day, and for the subsequent reward shift day during which we recorded neural activity, mice ran on a belt divided into three equal zones, each marked by a distinct tactile cue pattern (Fig. 1A; Velcro squares, paint marks, and hot glue spikes). A rotary encoder (Broadcom) attached to one axle transmitted speed and distance information to an Arduino-based state machine and MATLAB GUI (BPod, Sanworks) running custom protocols. Mice ran voluntarily to propel the treadmill and earn 5% sucrose water rewards delivered by a quiet solenoid motor (The Lee Company) to a lick port positioned near the mouse’s mouth. An infrared sensor in front of the lick port detected beam crossings by the animal’s tongue during licking movements. All behavioral data were streamed to a NI-DAQ breakout board acquisition system (National Instruments), which was then transmitted to a recording PC running Windows 11. Another Arduino (UNO R3) was programmed to generate a pseudo-random flipper pulse with a max up or down time of 0.5 ms. This signal was sent to both the NI-DAQ and the Imec card in the Neuropixels acquisition system and used post-hoc to synchronize timestamps sampled by the different clocks. Behavior was monitored in real time by streaming the data to a MATLAB GUI (WaveSurfer, Janelia).

**Figure 1.**
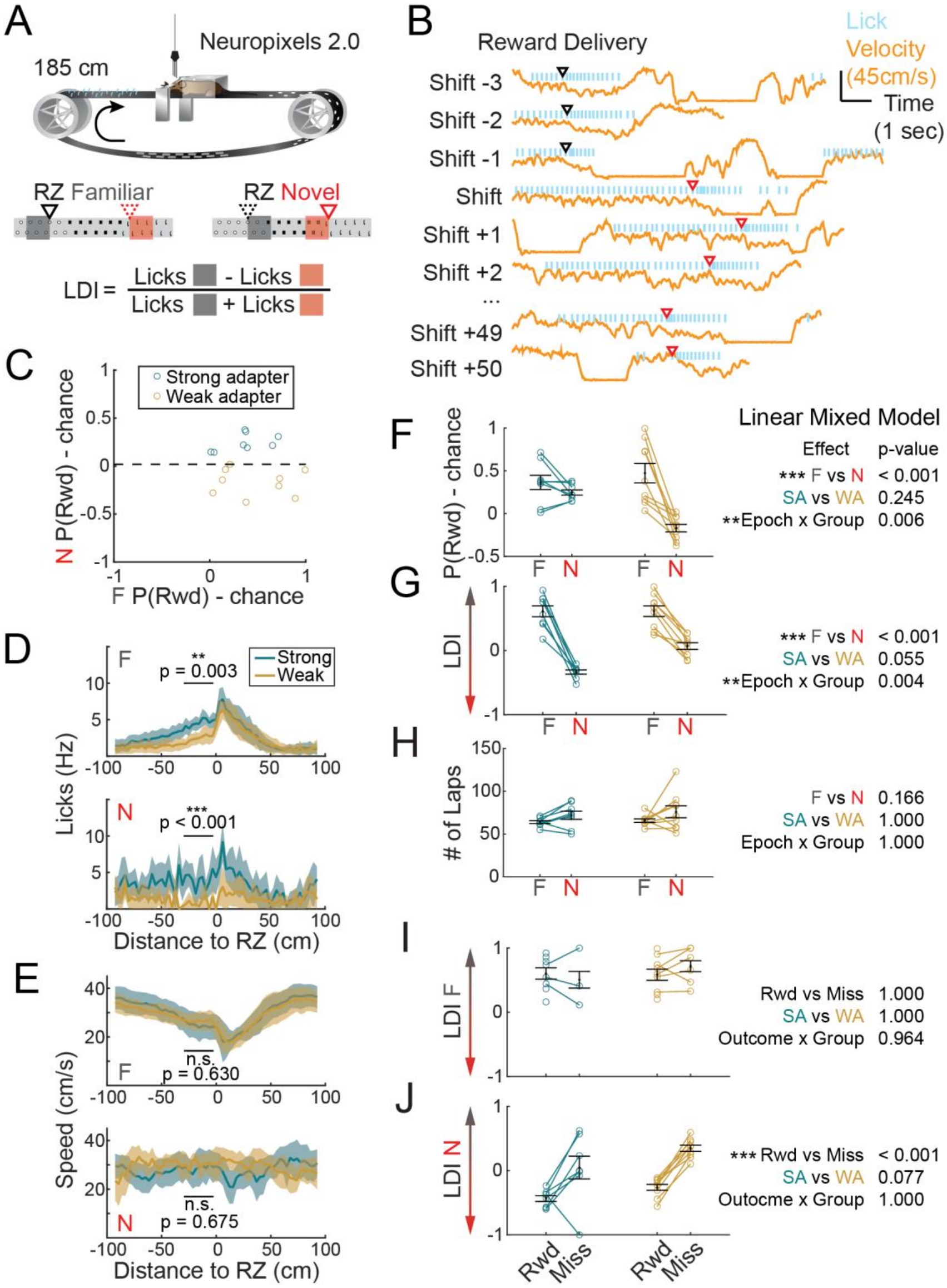
Some mice adapt more successfully to an operant reward shift in a familiar environment. (continued). **A)** Schematic of recording setup and behavioral task. A head-fixed mouse runs on a 185 cm linear treadmill with 62 cm cue zones and makes operant lick responses to earn a sucrose reward at the familiar (black triangle/patch) 30 cm reward zone (RZ). After 60-70 laps, the RZ was shifted to a novel fixed location for the remainder of the session (red triangle/patch). A Lick Discrimination Index (LDI) was calculated by epoch. In the familiar, the lick rate (Hz) 30 cm in advance of the familiar RZ minus the lick rate in the inactive novel RZ was divided by the sum of these rates. In the novel, the lick rate in the inactive familiar zone minus the lick rate 30 cm in advance of the novel RZ was divided by the sum of these rates. **B)** Example behavior from one mouse across consecutive laps around the RZ shift, and several laps later in the session. **C)** 17 mice were divided into strong or weak adapters by median split on a measure of their chance-adjusted post-shift reward probability at the novel reward zone (see Methods). **D)** Average lick rate of each adapter group across reward-aligned spatial positions in the familiar (top) and novel (bottom) RZ conditions. **E)** Same as D but for average speed. **F)** Reward probability does not differ between groups in the F epoch and drops significantly more in the weak adapter group in the N epoch. **G)** LDI does not differ by adapter group but significantly differs by epoch and with an interaction between group and epoch. **H)** No difference was found between groups or epochs in the number of laps run. **I-J)** LDI does not differ by lap outcome (rewarded or missed) in the familiar epoch (I) but favors the familiar reward zone on missed laps in the novel epoch (J). Shaded areas indicate the 95% confidence interval. Circles on bar graphs indicate individual mice (N = 8 strong adapters, 9 weak adapters). Error bars indicate S.E.M. Detailed statistical information is listed in Supplemental Table 1.

At least 7 days after surgery, mice were put on a water restriction protocol for the remainder of the experiment. Mouse body weight was recorded daily and maintained at 85% of baseline (ad libitum) body weight. Mice were acclimated to gentle handling for 15 minutes a day for five days prior to head-fixation and treadmill training. On the first day of head-fixation, mice were acclimated to the treadmill with a shaping protocol that delivered liquid sucrose rewards for short forward movements. The distance traveled to the next reward was rapidly increased as the mouse became acclimated, up to a single reward per lap delivered at a pseudo-random location on the belt. The reward droplet size was large at first but tapered off over serial training days to increase the number of laps completed before satiation.

On subsequent days, mice were trained on a blank belt with an operant protocol to lick across the length of the belt to find a hidden reward zone which began 90 cm wide and rapidly decreased to 30 cm as a distributed licking pattern arose. The location of the hidden zone was pseudo-randomly changed on each lap, with 5% of laps delivering reward non-operantly at the start of the reward zone. On the final day of training, the cued belt was used instead, with a fixed reward zone starting either 10 cm after the lap start for some mice or 40 cm for the rest. Mice typically focused their licking on this reward zone within 20-50 laps and achieved a high level of performance by the end of this day.

Due to the nature of performing acute silicon probe insertions, on training days mice were also acclimated to stand on the treadmill for a period of 30-35 minutes at the start of each session. This enabled insertion and resting time of the probe in the tissue while preventing the mouse from satiating on the reward prior to recording. A 5-minute brake period was introduced at the start of the third training day and increased in 5-10-minute increments over the following days. In total, treadmill training and brake acclimation typically lasted 5-7 days with 1-2 day breaks every two days.

On a day when online readouts after probe insertion confirmed accurate targeting and high unit yield, we performed recordings as follows: mice began on the familiar task for at least 50 laps to establish baseline behavior. Then the 30 cm reward zone was shifted 90 cm farther along the track and held at that position for the remainder of the recording. The operant lick contingency remained in effect, and the tactile cues on the belt remained unchanged before and after the shift. Each mouse experienced only one recording/reward shift day.

### *In vivo* extracellular Neuropixels recording

Each of the four shanks of the Neuropixels 2.0 probe was sharpened once on a BV-10 beveler (Sutter Instruments). Extension leads were soldered to the ground and reference pads. Prior to recording, each probe was cleansed in 100% isopropyl alcohol and then dipped 10 times in Cm-DiI dye (ThermoFisher C7001) to provide a histological reference for the recording position.

A multi-probe micromanipulator system (NewScale Technologies) was used to automatically insert probes. The probe was attached to the common ground and to the reference wire in the 1x PBS solution in the mouse’s head bar well. On the day of recording, the probe was zeroed at the brain surface and then inserted vertically through the dura at a rate of 200 µm/minute until it reached either the subiculum or CA1. Probe depth was evaluated in real time by examining the local field potential and the presence of identifiable action potentials. After passing through the pyramidal cell soma layer on all probe shanks, we paused the manipulator and reversed the probe 100 µm dorsally at 100 µm/minute. The 384 recording sites of the probe were divided evenly across all 4 shanks and chosen to maximize the previously identified CA1/subiculum pyramidal cell soma layer, most often the 4 banks closest to the tip. After insertion, the probe rested 15-20 minutes in the brain before recording.

Raw signals were amplified, filtered, and digitized at the headstage on the probe. SpikeGLX (https://billkarsh.github.io/SpikeGLX/) was used to collect broadband voltage traces at 30 kHz and the pseudo-random flipper pulse.

After the recording, the craniotomy was rinsed with 1x PBS and covered with Kwik-cast. The probe was washed in 100% isopropyl alcohol, followed by 24 hours in 1% Tergazyme solution (Alconox 1304-1), and finally rinsed in deionized water.

### Histology

Mice were perfused transcardially with 1x Phosphate Buffered Saline (PBS) followed by 4% paraformaldehyde (PFA). Brains were extracted and further fixed in 4% PFA for 2-14 days. The brains were then cut into 100 µm sagittal sections on a vibratome (Leica VT1000S) and mounted with DAPI Fluoromount-G (SouthernBiotech 0100-20) to counterstain cell nuclei. Slides were imaged (Leica M165FC Stereoscope) using a 500 ms exposure and 2x digital gain. Probe positioning marked by Cm-DiI-labeled tracks in the CA1, subiculum, and post-subiculum was verified by a non-blind experimenter using Fiji (Schindelin et al., 2012). To calculate proximal-to-distal distance, the position of each shank relative to the start of the CA1/subiculum border was measured using the native measurement tool in Fiji and then divided by the total distance from the start of the subiculum to the end of the subiculum for that slice (Figure S1-3).

### Behavioral analysis

Mice were divided into strong or weak adapters by a median split of their probability of receiving operant reward in the novel reward location epoch minus the chance level of receiving reward (N = 8 strong, 9 weak). Chance was determined by pseudo-randomly placing a 30 cm zone on every lap and checking whether any licks fell within it. This shuffle excluded the reward zone for that epoch and the 30 cm preceding the reward zone. Therefore, an animal licking only within those 60 cm would achieve a reward probability of 1 (Fig. 1C). The success probability under the shuffle was calculated over all laps, and 250 shuffles were averaged for each mouse. This metric penalized mice who licked continuously across the track rather than targeting their licking to the novel zone. A median split on their uncorrected reward probability metric produced similar behavioral and neural results with slight variations in group assignment. The weak and strong adapter groups each included male and female mice (Strong N = 5 F, 3 M; Weak N = 3 F, 6 M).

Behavior was aligned to the reward zone for each animal. Apart from confirming similar numbers of laps run in each epoch between groups, we included only 50 laps before and 50 laps after the reward shift in the analysis. A lick discrimination index (LDI) was calculated from the lick rates (Hz) in the two reward zones, using a 30 cm zone anticipatory to the currently rewarded location against the reward zone itself (30 cm-wide) for the unrewarded location. Specifically, in the familiar epoch, the lick rate within the eventual novel reward zone was subtracted from the lick rate in the zone anticipatory to the familiar reward zone. In the novel epoch, the lick rate in the zone anticipatory to the active novel reward zone was subtracted from the lick rate within the inactive familiar reward zone. In both epochs, this difference was divided by the sum of the two rates (Fig. 1A), yielding values between -1 and 1, with positive values indicating licking biased toward the familiar location and negative values toward the novel location. This method penalized animals for perseverating their behavior within the familiar reward zone after shift. Differences in lick rate and speed between the adapter groups were calculated using a t-test on the average lick rate or speed in the 30 cm zone anticipatory to the rewarded zone in each epoch (Fig. 1D-E). Linear mixed models were used to test main effects and interactions between groups and epochs, as well as between rewarded and missed laps (Fig. 1F-J). Lap-by-lap Pearson correlations were calculated for all 50 laps in each epoch for each animal, and the average correlation values were used to determine similarity of running pattern across groups and epochs using a linear mixed model (Fig. S4).

### Neural Data Processing

Neural recordings were spike-sorted using the Kilosort4 algorithm run with a SpikeInterface wrapper, which additionally handled high-pass filtering (400 Hz), ADC sweep alignment, and global median referencing (Buccino et al., 2020; Pachitariu et al., 2024). Default Kilosort4 parameters were used. Single unit clusters with less than 20% inter-spike-interval contamination were then manually validated for waveform shape, amplitude, and lack of drift using the Phy2 package (https://github.com/cortex-lab/phy). Neural time stamps were synchronized with behavior time stamps by aligning the leading edges of the pseudo-random flipper pulse recorded by each system. Clusters were designated as putative pyramidal units if the waveform template had a peak-valley time of 0.4 ms or greater (Csicsvari et al., 1999). Putative interneuron clusters were excluded from further analysis. The average LFP amplitude in the 150-250 Hz band was calculated at each electrode, and peaks in these frequencies were used to estimate the center and range of the pyramidal cell layer in CA1 and the subiculum. Only pyramidal clusters with peak waveforms within this layer were accepted for further analysis (total n = 184 CA1, 1003 subiculum units; strong adapters n = 99 CA1, 534 subiculum units; weak adapters n = 85 CA1, 469 subiculum units). Burst firing was defined as three or more spikes in a row with less than 8 ms inter-spike interval between each pair of spikes in the burst (Böhm et al., 2015). A burst index was calculated as the ratio of spikes in bursts to spikes not in bursts (Fig. S4). All of the following analyses, except for sharp wave ripple analyses, were performed on data from running periods (>4 cm/s animal speed) only.

### Spatial information and navigational reference frame

Spatial information (SI) was calculated as previously described (Skaggs et al., 1992). We identified units with significant SI using a shuffle procedure, in which each spike train was circularly shifted by at least 500 ms relative to the spatial position, and SI was recalculated for each shuffle. Units with true SI greater than 95% of a 250-shuffle distribution were accepted as significant. SI was independently calculated for the 50 laps in the familiar and novel epochs surrounding the reward shift lap. Differences in spatial information between epochs and adapter groups were quantified by linear mixed modeling (Fig. S4).

The preferred navigational reference frame of each unit with significant SI in both epochs was calculated as follows (Fig. 2 E-F). If the peak firing rate of the unit in the novel epoch shifted less than 30 cm in either direction (60 cm or one third of the belt length) of its peak in the familiar condition, it was considered Track Relative (TR). If instead the novel peak fell between 60 and 120 cm away (90 cm +/- 30 cm or half the belt length away), it was considered Reward Relative (RR). If the novel peak fell somewhere between these values, it was considered Intermediate (IR). IR units were included in the population vector correlations (see below), just like RR and TR spatial units. Linear mixed modeling was used to test differences between groups and unit types (Fig. 2G). Units with significant SI in only one epoch were designated F-only or N-only and visualized separately (Fig. S4).

**Figure 2.**
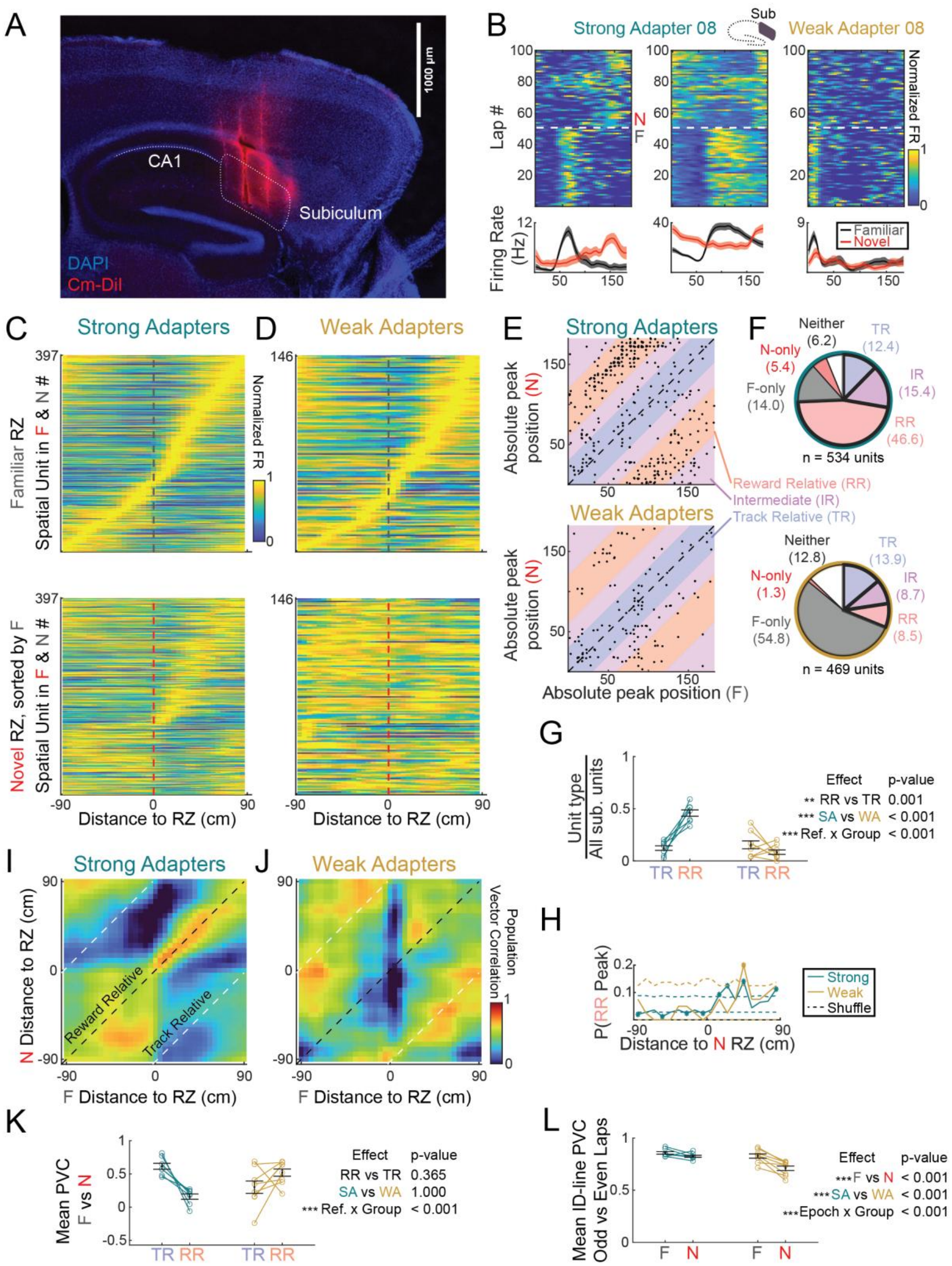
Subiculum units in strong adapters favor a reward-referenced spatial code at the single-unit and population level. (continued). **A)** Example histology showing four tracks from a 2.0 Neuropixels probe coated in CM-DiI (red) in the subiculum, counterstained with DAPI (blue) to mark cell nuclei. **B)** Example subiculum units recorded from two mice exhibiting a variety of spatial tuning patterns before and after the shift. Heatmaps show normalized firing rate (FR) across laps and spatial positions. The white dashed line indicates the lap of the RZ shift. Lower plots show lap-averaged firing rate in each epoch. **C-D)** Normalized, lap-averaged spatial firing rate in familiar (top, F) and novel (bottom, N) epochs of all strong (C) and weak (D) adapter putative pyramidal units with significant spatial information (shuffle-tested) in both the F and N epochs, sorted by peak FR location in the F epoch. All units are aligned to the reward zone (RZ) start, indicated by the dashed line. **E)** Scatter plots of strong (top) and weak (bottom) adapter unit field peak locations in the F versus N conditions. Each dot is a unit with significant spatial information in both epochs. Colored regions indicate a 30 cm zone around the identity line, off-diagonal, or other, used to categorize units as Track-Relative (TR), Reward-Relative (RR), or Intermediate (IR), respectively. **F)** Summary of percentages of spatial and non-spatial subiculum units across all strong (N = 7 mice; n = 534 units) and weak adapters. (N = 8 mice; n = 469 units). **G)** The ratio of RR units out of all subiculum units is higher in the strong adapters (SA) than the weak (WA). **H)** Spatial probability of the RR unit peaks in the novel condition separately by adapter group. Starred bins exceed the 95% confidence interval of a shuffle distribution (dashed lines). **I-J)** Population vector correlation (PVC) between the firing rate maps of all SA (I) or WA (J) units in each epoch aligned to reward delivery. The identity line corresponds to an RR reference frame, while a 90 cm shift corresponds to a TR reference frame. **K)** Strong adapters utilize a stronger RR reference (Ref.) than weak adapters. **L)** The mean identity (ID)-line PVC between odd and even laps drops more strongly in the novel epoch for weak adapters. Shaded areas indicate 95% confidence intervals. Circles indicate the mean of individual mice (N = 7 strong; 8 weak adapters). Error bars indicate S.E.M. Detailed statistical information is listed in Supplemental Table 1.

To test whether units remapped spatially above chance levels, we binned peak locations of RR units in the novel condition into 10 cm spatial bins (Fig. 2H). We created a null distribution by shuffling the bin of the novel peak 1000 times. Bins from the actual distribution falling outside a 95% confidence interval were treated as significant, and weak and strong adapters were analyzed and shuffled separately.

### Population Vector Correlations

Population vector correlations (PVCs) between firing rate maps were generated as previously described (Leutgeb et al., 2005). PVCs were calculated for each mouse between the rate maps in the familiar and novel epochs (Fig. 2I, J) or within-epoch on odd and even laps (Fig. 2L). Briefly, the spatially binned firing rate for each unit was averaged over all laps of that type (by epoch or odd/even within epoch) and normalized. The Pearson correlation between rate maps of all units was then computed on a bin-by-bin basis for each spatial position. The rate maps of all units within the adapter groups were combined, and the group-level PVC was generated in Fig. 2I-J for visualization purposes only.

To examine the relative strength of RR or TR encoding in each animal, the average correlation of the bins along the identity line was compared against the average correlation of the bins along the 90 cm off-diagonal with a linear mixed model (Fig. 2K). The same was repeated for within-epoch correlations to compare the stability of the odd and even rate maps (Fig. 2L).

### Speed tuning

The firing rate of each unit was binned in 2 cm/s bins. Bins with less than one second of occupancy were removed, as were bins with less than 4 cm/s speed. Then, a linear regression was fit to estimate the slope of firing rate vs. animal speed. For analyses on stronger and weaker speed tuning in the subiculum (Figs. S4, S5), a linear regression between speed and firing rate in all units was determined. The median split of the absolute value of the regression slope separated the significantly spatial units in both epochs (Fig. S4) or all units (Fig. S5) on a per-animal basis. PVC and decoding analysis were then repeated on each weaker or stronger speed-tuned data subset.

### Decoders

One-step Bayesian decoding was applied to infer each animal’s spatial position given the spikes within a 500 ms sliding window in each epoch. Briefly, *P*(*x*|*spikes*), where *x* is linear track position, was calculated from the prior probabilities for *spikes* and spatial position and the conditional probability of the spatial rate map of each unit in the familiar or novel reward location condition. All putative pyramidal subiculum or CA1 units were used in each animal, regardless of their spatial information score. We applied Bayes’ rule as follows:

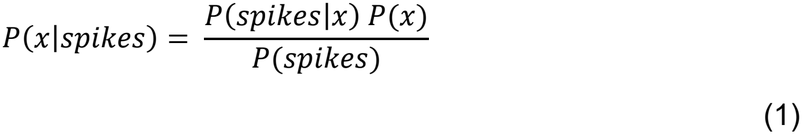

Where *P*(*spikes*|*x*) is the conditional probability of spiking given spatial position, essentially the rate map of all units in either epoch. *P*(*x*) is the probability the animal occupied the spatial position within that epoch. *P*(*spikes*) was calculated as the probability of spikes over all spatial positions. To account for high firing rates in the subiculum, the natural log of the spike counts was used, and the posterior exponentiated before being normalized into a probability distribution over all spatial bins. At each time step, the 5 cm spatial bin of highest posterior probability was taken as the decoded location. The magnitude of the posterior probability was used as decoder confidence. Decoded error was calculated as the circular distance between the decoded position and the average of the animal’s actual position in that window, and a t-test was used to compare groups (Fig. 3B). The decoded data were then shuffled 1000 times relative to the actual position, and the error was recalculated for each shuffle to generate a null distribution. The decoder was trained using leave-one-out cross-validation where data from a single lap was omitted for the purpose of calculating the rate map, and the remaining data used to infer position in the held-out lap. Each lap was omitted to reconstruct the full trajectory over all held-out laps.

**Figure 3.**
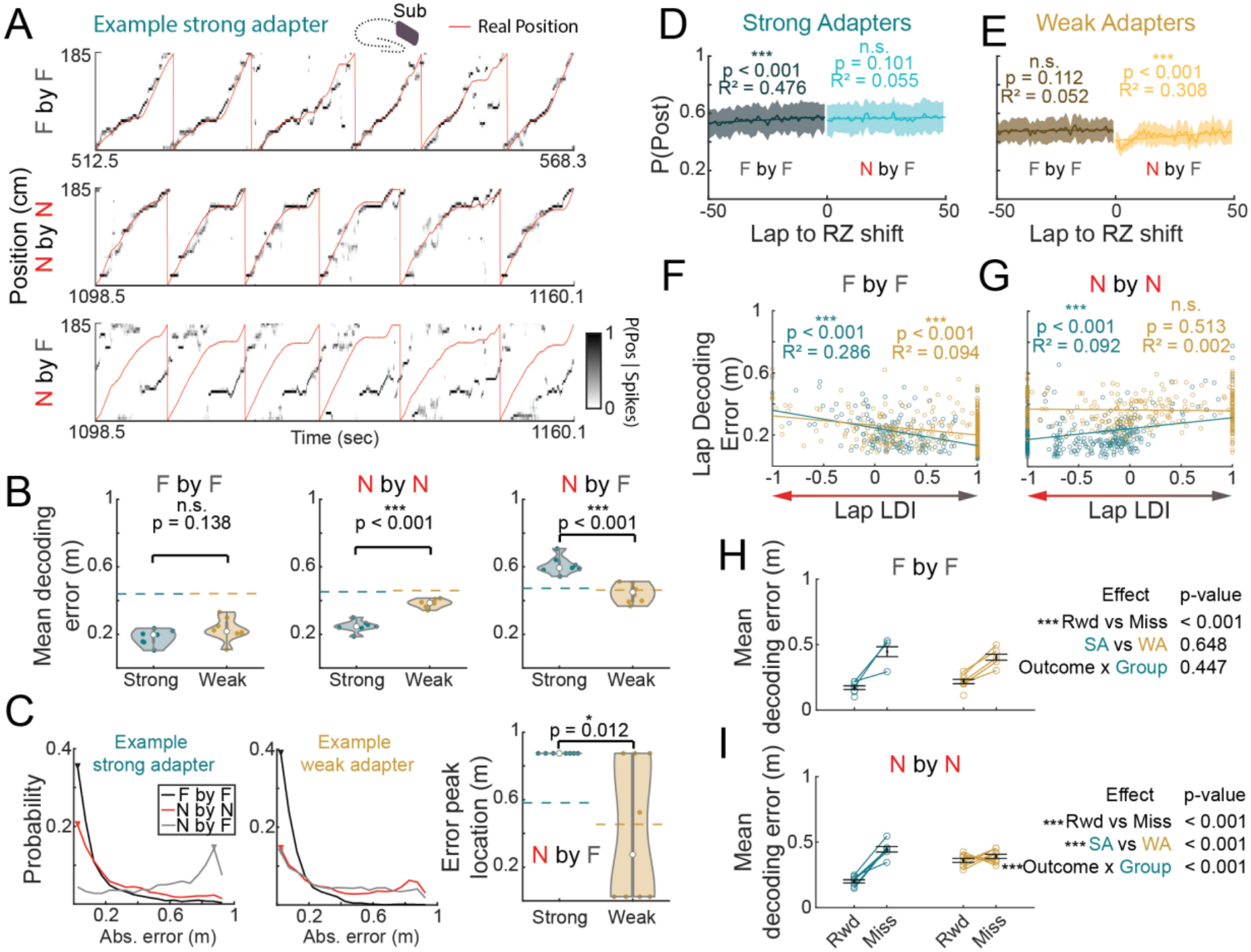
Strong adapter mice show better spatial decoding in the subiculum after reward shift. **A)** Example Bayesian spatial decoding using all putative pyramidal subiculum units with leave-one-out cross-validation in a strong adapter mouse. Top: Familiar position decoded using the familiar rate map (F by F). Middle: Novel position decoded using the novel rate map (N by N). Bottom: Novel position decoded using the familiar rate map (N by F). **B)** Mean Euclidean decoder error does not differ for F by F (left) but is lower in strong adapters for N by N (middle) and is closer to 90 cm for N by F (right) decoding (Dots indicate mice). All decoders performed differently from shuffle chance (dashed line) except the Weak Adapter N by F decoder. **C)** Decoder error was binned between 0 and 92.5 cm, and the peak error (triangle) was found for each decoder in each mouse. Examples of strong (left) and weak (middle) adapter mice are shown. Right: The N by F decoding results in 90 cm error peaks for all strong adapters, and fewer for weak adapters. **D)** Strong adapter posterior probability (decoder confidence) increases slightly with lap experience in the familiar condition, and plateaus at a high level when decoding N by F. **E)** Weak adapter posterior probability remains high and stable in F by F but transiently decreases after the shift and increases significantly with lap number. **F)** LDI correlates negatively with F by F decoding error for both adapter groups. Circles indicate individual laps. **G)** Strong adapters flip the sign of correlation when decoding N by N, and weak adapters lose correlation. **H)** F by F decoding error is higher on rewarded (Rwd) and miss-reward laps in both adapter groups. Not all mice had errors in all epochs. Circles indicate mouse averages. **I)** After shift, only the strong adapter group shows higher decoding error on miss laps. Shaded areas indicate the 95% confidence interval (N = 7 strong; 8 weak adapters). Error bars indicate S.E.M. Detailed statistical information is listed in Supplemental Table 1.

To estimate the spatial bin of greatest decoding probability, we binned the decoder error in the novel condition decoded by the familiar rate map into 5 cm bins and found the peak of this distribution. A t-test was used to compare groups (Fig. 3C). Linear regressions were fit to the decoder confidence before and after the shift, and the Pearson correlation was found between laps and confidence (Fig. 3D-E). Linear regressions were used on a per-lap basis to model the relationship between LDI and decoding error by epoch (Fig. 3F-G). Linear mixed models were used to test for effects of group and lap outcome (rewarded or missed) in each epoch (Fig. 3H-I).

### Downsampling Subiculum

To match either firing rates or unit yields, the subiculum dataset was downsampled as follows. To downsample for units, we identified the number of CA1 units with significant spatial tuning in both epochs and took a random sample without replacement of subiculum units with significant spatial tuning 1000 times for each mouse. For each of these bootstrap samples, the PVC was recalculated based on just these subsampled units and then averaged over mice for each shuffle. The same procedure was used to calculate the fraction of RR units from each sample. For the decoders, the average number of CA1 units was found across all mice. Then, on a per-animal basis, an equal number of subiculum units were drawn and a new decoder run on each bootstrap sample. The decoding error was averaged over all mice for each shuffle. A permutation test of the true CA1 and subiculum means was performed against each downsampled distribution (Fig. 4I, J, M, N).

**Figure 4.**
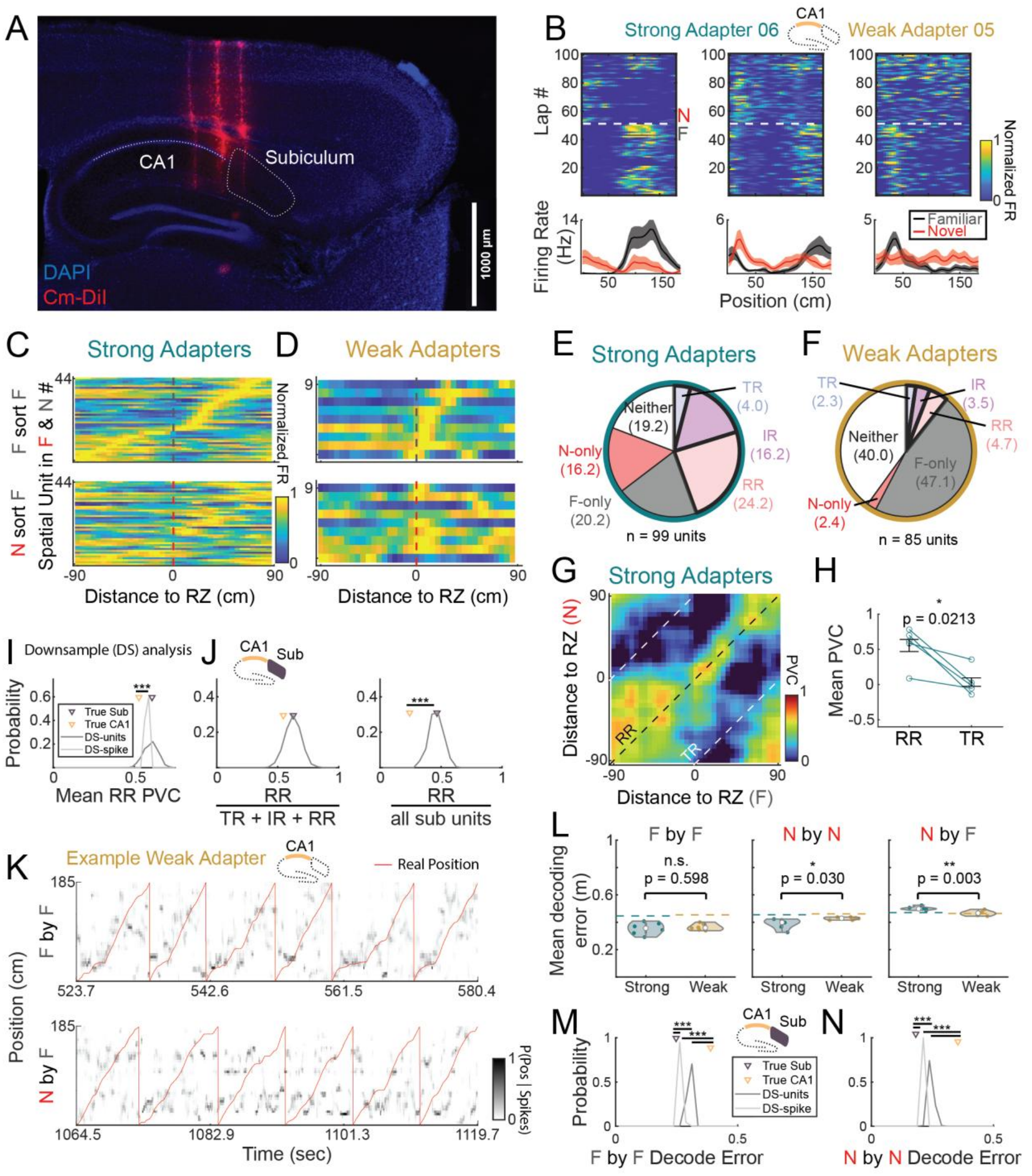
Strong adapters show stronger RR spatial encoding in CA1, but relatively less in CA1 than in the subiculum. **A)** Example histology showing the four tracks from a Neuropixels 2.0 probe coated in CM-DiI (red) in the subiculum and CA1, counterstained with DAPI (blue) to mark cell nuclei. **B)** Example CA1 units recorded from two mice exhibiting a variety of spatial tuning patterns before and after the shift. Heatmaps show normalized firing rate (FR) across laps and spatial positions. The white dashed line indicates the lap of the RZ shift. Lower plots show lap-averaged firing rate in each epoch. **C-D)** Normalized, lap-averaged spatial firing rate in familiar (top) and novel (bottom) epochs of all strong (C) or weak (D) adapter putative pyramidal units with significant spatial information in both epochs, sorted by peak FR location in the familiar epoch. All units aligned to RZ start, indicated by the dashed line. **E-F)** Summary of percentages of spatial and non-spatial units in CA1 across all strong (E; N = 5 mice; n = 99 units) and weak adapters (F; N = 6; n = 85 units). **G)** PVC between the firing rate maps of all units in C in each epoch aligned to reward delivery. **H)** The CA1 of strong adapters utilizes a stronger RR reference frame. **I-J)** CA1 has relatively lower RR PVC coding (I) even after downsampling and bootstrapping the units and spikes from the subiculum. The subiculum and CA1 have similar proportions of RR units among units that are spatially tuned in both epochs, but the subiculum has a higher number of RR units among all recorded units (J). **K)** Example Bayesian spatial decoding using all putative pyramidal CA1 units from a weak adapter mouse, showing F by F and N by F decoding. **L)** CA1 decoder error is lower than chance and not different between adapter groups in the familiar epoch (left). Strong adapters have less error when decoding N by N (middle) and error closer to 90 cm when decoding N by F than weak adapters (right). **M-N)** CA1 has higher F by F (M) and N by N (N) decoding error than the subiculum, even after downsampling and bootstrapping subiculum units and spikes. Shaded areas indicate the 95% confidence interval. Circles indicate the mean of individual mice (N = 5 strong; 6 weak adapters). Error bars indicate S.E.M. Detailed statistical information is listed in Supplemental Table 1.

To downsample for spikes, we calculated the ratio of CA1 to subiculum spikes in our dataset as previously described (Kitanishi et al., 2021), which came to 0.3432. For each subiculum unit, ∼66% of its spikes were randomly removed in each shuffle. The PVC, reference frame type (IR, TR, or RR), and decoding were recalculated based on the downsampled spikes for each shuffle, unit, and mouse, and then averaged over all mice for each shuffle.

Sharp wave ripple analysis

Sharp wave ripples (SPW-Rs) were detected as previously described (Tingley & Buzsáki, 2020). Briefly, the envelope of the 150-250 Hz signal at the center of the pyramidal cell layer was calculated using the Hilbert transform. Ripple peaks over 5 standard deviations of the mean were located, merged if nearby, and thresholded for running speed less than 4 cm/s. Ripple duration was estimated as the time window between the rising and falling of the envelope over 3 standard deviations. Events less than 15 ms or over 250 ms were discarded. Where possible, we selected an electrode in the CA1 pyramidal layer as the ripple reference; in mice with no CA1 shanks, we used the subiculum shank most proximal to CA1. We calculated the number and duration of ripples from this shank.

To test for significant ripple participation, we used a shuffling and global confidence band procedure (Fujisawa et al., 2008). For each unit, spikes within +/- 125 ms of each ripple peak were binned in 0.5 ms bins. The spike trains were then circularly shuffled relative to the LFP and re-binned to create a 250-shuffle null distribution. To account for the arbitrary bin size, we then calculated point-wise and global confidence bands. Briefly, global family-wise error rate was controlled by checking the proportion of data that fell above or below the shuffle distribution, starting at 5% point-wise error and making it iteratively stricter (smaller) until the family-wise error rate reached 5%. Then, so long as one bin fell beyond the strictest global confidence band, the unit was accepted as significantly modulated. Linear mixed models were used to test for group and epoch effects of ripple participation, rate, and duration (Fig. 5).

**Figure 5.**
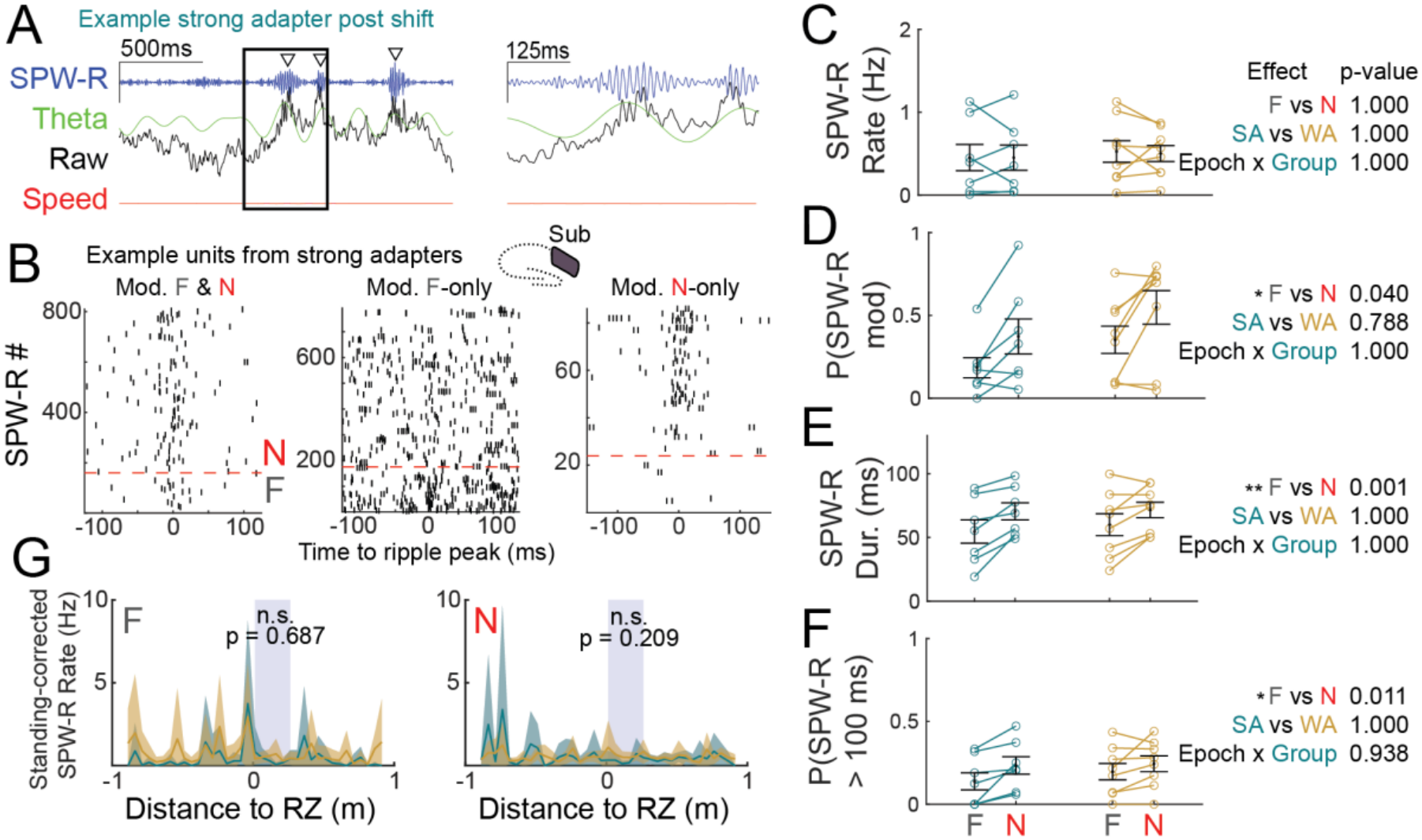
Subiculum units are more strongly modulated by sharp wave ripples after reward shift. **A)** Example sharp wave ripples (SPW-R) detected from a strong adapter during standing after reward zone (RZ) shift. 150-250 Hz filter (blue), 6-10 Hz filter (green), raw (black), and mouse speed (red). The right panel zooms in on the black box on the left. **B)** Example firing rasters (ticks are spikes) of three subiculum units with significant firing rate modulation to SPW-Rs in both conditions (top), familiar only (middle), or novel only conditions (bottom). Ripples above the red dashed line occurred after the RZ shift. **C)** Standing SPW-R rate does not differ by epoch or adapter group. **D)** Probability of units significantly modulated by SPW-R increases after RZ shift in both adapter groups. **E)** SPW-R duration increases after RZ shift. **F)** The probability of SPW-Rs greater than 100ms increases after the shift. **G)** SPW-R rate does not differ between adapter groups in the 30 cm RZ in the familiar (left) or novel (right) epochs. The blue box indicates the RZ. Shaded areas indicate the 95% confidence intervals. Circles indicate individual mice (N = 7 strong; 8 weak adapters). Error bars indicate S.E.M. Detailed statistical information is listed in Supplemental Table 1.

### Manifolds

We analyzed the 50 laps immediately preceding the reward shift in one session per animal (n = 15 mice: 7 strong and 8 weak adapters). Subicular spikes were counted in 1.5 s windows, advanced in 100 ms steps, and converted to firing rates. We kept windows with a running speed ≥ 4 cm/s at their center. For each animal, units with a mean rate below 0.5 Hz in these windows were excluded (49 of 1,003 units; 0-8 per animal). Including all 1,003 units, with no rate cutoff, did not change the conclusions. The remaining units (24-123 per animal) were z-scored, and principal component analysis (PCA) was performed on their activity. The first three PCs explained 34.6 ± 5.1% of the variance (mean ± SD across animals). Loops used PCs 1 and 2 (28.2 ± 4.4%). For each lap, PC scores were averaged in 50 position bins (3.7 cm) and joined into a closed loop. Mean loops were bin-wise averages over the 50 laps (Fig. 6A-B).

**Figure 6.**
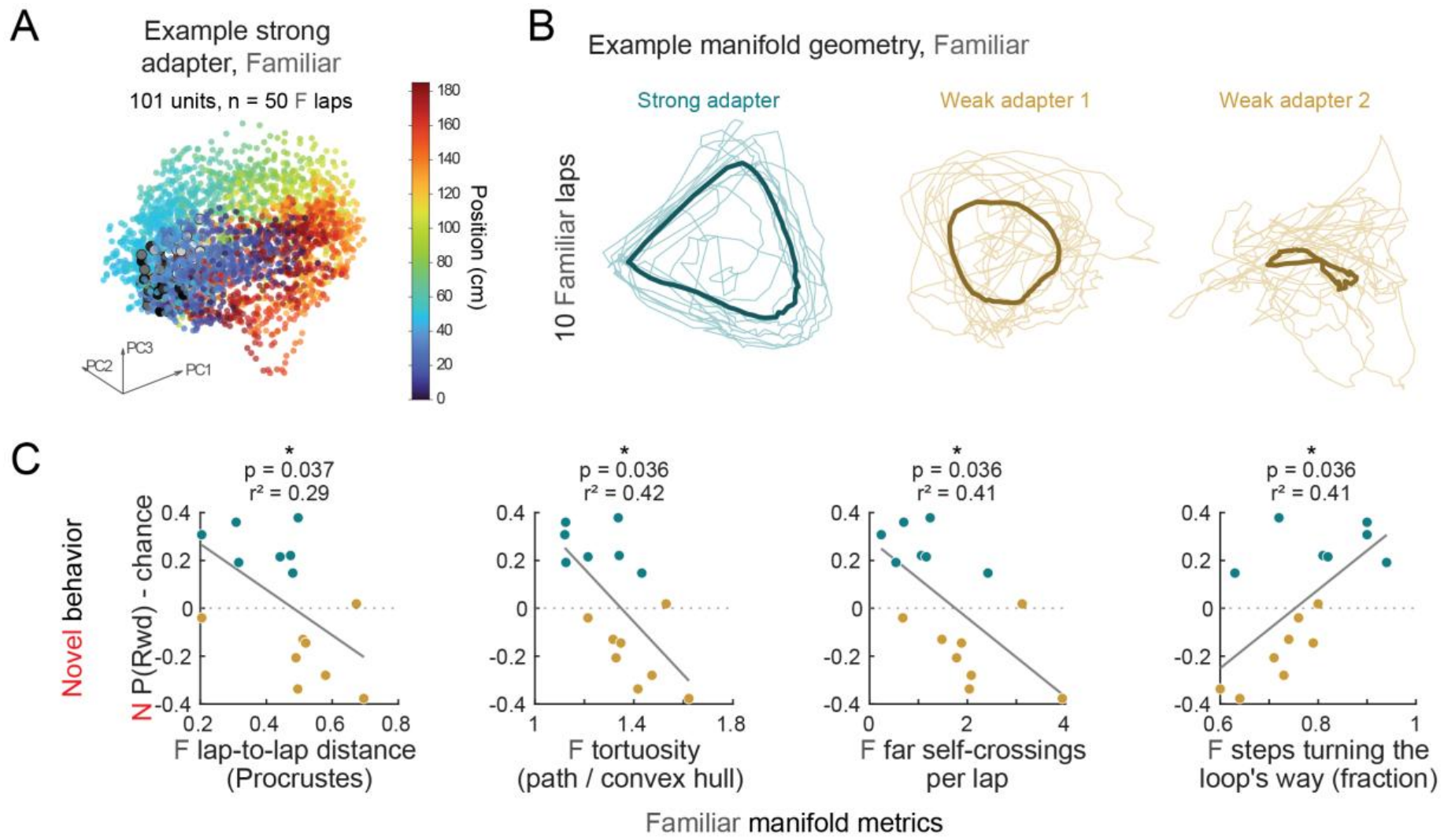
Consistent pre-shift population loops in the subiculum correlate with better adaptation after the reward shift. **A)** Subiculum population activity of one strong adapter (n = 101 units) during the 50 laps in the Familiar (F) epoch, projected onto the first three principal components (PCs). Each dot is one 1.5 s window (100 ms steps) taken while the animal was running (≥4 cm/s), colored by its position on the 185 cm track. Black-edged dots mark the window nearest to the RZ on each lap, shaded from white (first lap) to black (last lap). **B)** Familiar (F) epoch population loops in PC1-2 space for three animals: a strong adapter (left), a weak adapter with modest post-shift operant success (middle), and a weak adapter with low post-shift operant success (right). Thin lines show 10 of the 50 pre-shift laps (every fifth lap); the thick line is the mean loop over all 50 laps. Each panel is centered on the mean loop and scaled separately. **C)** From left to right: F epoch lap-to-lap Procrustes distance, tortuosity index, far self-crossings per lap, and fraction of steps turning the loop’s way, plotted against post-shift (N epoch) performance (rewarded laps above chance) for each animal (N = 15). Gray line, linear fit; dotted line, chance. Circles indicate individual mice (N = 7 strong; 8 weak adapters). Bars indicate group medians. Detailed statistical information is listed in Supplemental Table 1.

We computed four measures: (i) lap-to-lap distance, the mean Procrustes distance over all 1,225 lap pairs, with points matched by position and translation, scale, rotation and reflection removed (0 = identical shapes); (ii) tortuosity, the loop’s path length divided by its convex-hull perimeter; (iii) far self-crossings, the mean number per lap of crossings between segments more than 10 bins (37 cm) apart along the loop; and (iv) steps turning the loop’s way, the fraction of angular steps around the loop’s centroid that followed its overall direction (Fig. S6A).

Adaptation was measured as rewarded laps above chance (see paragraph on “Behavioral analysis”). For lap-to-lap speed and lick correlation, we computed each pre-shift lap’s mean speed and lick rate in the same 50 bins, including stationary periods and all licks. Occupancy time, time-weighted speed, and lick counts were smoothed with a circular Gaussian (σ = 1 bin) before division, and unvisited bins were excluded. Stereotypy was the mean Pearson correlation across lap pairs with at least 10 shared bins (Fig. S6). Laps without licks were excluded from the lick analysis (one lap in each of two animals). Associations between each measure and adaptation were tested by least-squares linear regression across animals. We report Pearson’s r² (partial r² for models with covariates), the slope β ± SE, and t on n − 2 − k degrees of freedom (k = number of covariates), with two-sided p. To test whether behavior or unit number accounted for the associations, we repeated each regression with speed stereotypy, lick stereotypy and the number of units as covariates (Fig. S6). Groups were compared with two-sided exact Wilcoxon rank-sum tests. Each animal contributed one value per measure.

### Experimental Design and Statistical Analysis

Precise descriptions of all experiments and analytical methods are covered in the preceding sections. The experiments were not pre-registered. All statistics were run as Pearson correlations, t-tests, paired t-tests, permutation tests, or linear mixed effects models with significance set at p < 0.05 unless otherwise described. All relevant statistical information is reported in Supplemental Table 1.

### Code/Software

SpikeGLX (https://github.com/billkarsh/SpikeGLX) run on a Windows 11 PC was used to acquire the Neuropixels data. The binary output files were run through Kilosort4 (Pachitariu et al., 2024) using a SpikeInterface wrapper (Buccino et al., 2020) and a custom Python pipeline, including manual curation with Phy (https://github.com/cortex-lab/phy). MATLAB 2024a was used for subsequent analyses with custom code available at https://github.com/YesterdaySam/g_lab_npx/.

### Data Availability

All data will be made available upon reasonable request to the corresponding author

## Results

### Some mice adapt more successfully to operant reward shift in a familiar environment

To examine how the subiculum integrates different reference frame information during memory updating, we used Neuropixels probes to record single-unit activity from head-fixed mice running on a 185 cm linear track treadmill during a reward shift task (Fig. 1A). Mice received sucrose reward once per lap if they licked operantly within a 30 cm reward zone (RZ) at a fixed location relative to tactile cues on the belt surface. Prior to recording, mice were trained to a single RZ location (familiar RZ, see Methods). During the RZ shift experiment, mice ran the first 60-70 laps as normal with the familiar RZ and typically showed predictive slowing and licking ahead of the RZ, indicating reward expectation (Fig. 1B). Then the RZ was shifted 90 cm, i.e., halfway across the track, to a novel location and remained at that location on all subsequent laps in that session. To compare equal numbers of laps, all analyses were restricted to the 50 laps before (familiar epoch) and the 50 laps after (novel epoch) the shift. About half the mice learned to operantly lick in the novel RZ and showed some predictive licking in the zone leading up to the novel RZ (Fig. 1B), whereas the others failed to consistently lick in the novel RZ. We quantified behavioral adaptation by calculating a probability of reward index, P(Rwd), corrected for chance (see Methods), and split the mice into strong and weak adapters using a median split of their chance-corrected reward probability in the novel epoch (Fig. 1C).

To validate this separation, we examined the licking behavior in each group and found that the strong adapters had higher lick rate in the anticipatory zone leading up to reward in both epochs (Fig. 1D) even while running speed was matched across groups and epochs (Fig. 1E). Both groups had similar chance-corrected reward probability in the familiar epoch, but this probability dropped significantly after the shift in a group dependent manner as expected due to the median split (Fig. 1F). To further quantify this, we calculated a lick discrimination index (LDI) with values closer to 1 preferring licking anticipatory to the familiar RZ and closer to –1 preferring licking anticipatory to the novel RZ (Fig. 1A, Methods). LDI was high in the familiar epoch in both groups, lower in the novel epoch, and with a significant interaction between group and epoch indicating that strong adapter mice targeted their operant behavior more toward the novel location (Fig. 1G). Mice did not run different numbers of laps by group or epoch (Fig. 1H). Therefore, while gross behavior was maintained across groups in terms of speed, laps, and success in the familiar epoch, differences in lick targeting contributed to differential success after the reward shift.

We also analyzed rewarded (rwd.) and unrewarded (miss) laps by adapter group and found no difference in LDI in the familiar epoch (Fig. 1I), but a significant main effect of higher LDI on miss laps in the novel epoch (Fig. 1J). Therefore, weak adapters were able to target their licking to the novel reward zone and differed from strong adapters primarily in the number of successful laps after the shift.

### Subiculum units in strong adapters favor a reward-referenced spatial code at the single-unit and population level

We recorded a total of 1187 well-isolated putative pyramidal units from the CA1 (n = 184) and subiculum (n = 1003) using Neuropixels 2.0 probes as mice performed the reward shift task (Fig. 2A). Post-hoc histology was used to confirm shank targeting in each animal (Fig. S1, S2). To validate the capacity of Kilosort4 to accurately sort subiculum units, we examined the bursting properties of putative pyramidal units in the subiculum. Units exhibited a burst index between 0 and 21.458, with an average of 0.324, and a burst inter-spike interval between 2.133 ms and 5.097 ms, with an average of 3.344 +/-0.432 ms (mean +/- SD). These values are comparable with reports of subiculum burst index *in vitro* (Böhm et al., 2015) and burst ISI values from juxtacellular single-cell recordings *in vivo* (Simonnet & Brecht, 2019). In line with previous studies (Kim et al., 2012; Kitanishi et al., 2021), we also noted that average firing rate and speed tuning increased across the proximal-to-distal axis of the subiculum, although spatial information did not (Fig. S3). Subiculum units displayed higher firing rates and burst indices than CA1 (Fig. S4A, B), as previously observed (Jarsky et al., 2008). Lastly, we confirmed similar numbers of putative pyramidal units between adapter groups in both the subiculum and CA1 (Fig. S4C, D).

Focusing on the subiculum, strong and weak adapters had similar proportions of spatially tuned units in the familiar epoch, but the weak adapter group lost many units with significant spatial tuning after the shift (Fig. S4E). In line with previous work (Diba & Buzsáki, 2008; McNaughton et al., 1983), we also saw a systematic increase in firing rate between standing and running states. However, firing rates were matched across groups (Fig. S4F, G), including a small increase in running firing rate (∼0.3 Hz) in the novel epoch. Both groups lost equivalent spatial information in significantly tuned spatial units after the shift (Fig. S4I). Therefore, we proceeded to analyze differences in neural representations between the behavior groups that were otherwise matched for unit counts, firing rate, and spatial information prior to the shift.

Single units in the subiculum displayed a variety of spatial firing patterns in response to the RZ shift, including remapping, gaining or losing spatial tuning, and maintaining their existing field (Fig. 2B). We sorted the normalized firing rate maps of all units with significant spatial tuning in both epochs by their peak location in the familiar epoch (Fig. 2C, D). In both groups, these units tiled the entire track in the familiar epoch, as did units with spatial tuning in only one epoch (Fig. S4L, M). However, when sorted by their familiar-epoch peaks, units from strong adapters maintained a more similar map relative to the RZ after the shift than those from weak adapters (Fig. 2C, D, bottom panels), suggesting a reward-relative reference frame.

We further analyzed the units with significant spatial tuning in both epochs. First, we compared the absolute peak firing location in both epochs and saw a relative enrichment of units whose peaks shifted 90 cm in the novel epoch, matching the reward shift (Fig. 2E). We labeled units that maintained their peak within 30 cm of the identity line as track-relative (TR), units that shifted their peak to within 30 cm of the off-diagonal as reward-relative (RR), and all other units as intermediate (IR) (Qian et al., 2025; Sosa et al., 2025). We observed a much larger proportion of RR spatial units in the strong adapter group (46.6%) than in the weak adapter group (8.5%, Fig. 2F), a pattern observed in all strong adapter mice (Fig. 2G), suggesting that these animals employed a reward-referenced spatial representation. There was a significant main effect of group on the novel epoch spatial information, but not on firing rate, in both RR and TR units (Fig. S4J, K), indicating an overall worse representation in the weak adapters. We proceeded to examine the relative proportion of RR unit peak locations in the novel condition across the belt and found a relative overrepresentation 0-90 cm after the reward for strong adapters (Fig. 2H). Therefore, mice with greater task flexibility had more spatial units that shifted based on the reward location, and these units represented more than just the locations immediately around the reward.

To quantify these observations at the population level, we calculated the population vector correlation (PVC) of all units with significant spatial activity in both epochs by correlating the rate maps before and after the shift. As expected, based on the higher proportion of RR units in the strong adapter group, mice that successfully shifted exhibited a stronger correlation in the RR reference frame compared to the weak adapters (Fig. 2I, J). We quantified this using a linear mixed model and found a significant interaction between the reference frame and the adapter group (Fig. 2K). As a control, we correlated odd and even laps in both groups and epochs and found main effects of group and epoch, as well as an interaction (Fig. 2L), indicating less stable novel-epoch maps in weak adapters. Reduced map stability would attenuate both RR and TR correlations rather than reverse their order, yet weak adapters showed the opposite preference to strong adapters (Fig. 2K). Together, we interpret these results to mean that an RR reference frame predominates at the population level in animals that succeed on the updated reward contingency.

Subiculum cells are known to conjunctively encode speed and position (Kitanishi et al., 2021; Ledergerber et al., 2021), suggesting that the preponderance of RR spatial units may reflect conjunctive speed encoding and novel RZ-targeted running behavior. First, we confirmed that, after correction for multiple comparisons, there was no difference in lap-by-lap speed correlation between adapter groups (Fig. S4H). We further calculated the correlation between speed and firing rate for the units with significant spatial tuning in both epochs. We then median split these data by the strength of this correlation and repeated the above analyses. Both the stronger and weaker speed-modulated data subsets exhibited the same trends observed across the full dataset (Fig. S4N-Q). The PVCs showed the same differences in RR and TR representation between the strong and weak adapters. Therefore, units with all ranges of speed tuning contributed to the RR and TR representational differences in the strong and weak adapters.

### Strong adapter mice show better spatial decoding in subiculum after reward shift

We next employed a naïve Bayesian decoder to validate these results independently of any threshold for classifying units as spatially tuned. Using all putative pyramidal subiculum units resulted in reliable decoding of spatial position in the familiar epoch using the familiar rate map, and the same for the novel epoch using the novel rate map (Fig. 3A). We noted a close to 90 cm offset in decoded positions when using the familiar rate map to decode the novel epoch (Fig. 3A). We confirmed that the decoders performed better than shuffle chance in each condition decoded by its own rate map (Fig. 3B). However, the strong adapters exhibited lower decoding error than the weak in the novel epoch, and only strong adapters decoded closer to a 90 cm error when using the familiar map to decode novel position (Fig. 3B). By binning the novel by familiar decoding error for each mouse, we observed the peak density of these errors fell at 90 cm in the strong, and a variety of positions between 0 and 90 cm in the weak adapters (Fig. 3C). Finally, the novel by familiar decoder confidence, i.e., P(post), dropped immediately after the shift in the weak adapters, indicating transiently greater uncertainty in position estimation (Fig. 3D, E). In line with the PVC findings, these results provided additional evidence for a stronger RR reference frame in the strong than in the weak adapters.

Then we asked whether neural dynamics covaried with behavior. We correlated the lick discrimination index against average decoding accuracy and found a significant inverse correlation in both adapter groups in the familiar epoch (Fig. 3F). However, when decoding the novel epoch by the novel rate map, only the strong adapters maintained a significant relationship that was reversed such that low decoding error was associated with licking anticipatory to the novel zone (Fig. 3G). Further, error was low on successful rewarded laps, and higher on missed-reward laps in the familiar epoch in both groups (Fig. 3H). In the novel condition, however, only the strong adapter group maintained this lap-success by error relationship (Fig. 3I). Together, these results indicate a relationship between anticipatory licking behavior, reward outcome, and neural decoding that differed based on the animals’ success in the novel epoch. Particularly, in weak adapters, decoding error remained high even on rewarded laps in which licking was correctly targeted to the novel zone (Fig. 1J), indicating that successful laps in these mice were not accompanied by an accurate neural representation in the subiculum.

To control for the effects of speed tuning, we also repeated these decoding analyses on a median split of the units by their speed tuning strength (Fig. S5). Weaker and stronger speed-tuned units recapitulated all findings from the full dataset, including equivalent error between adapter groups in the familiar epoch, superior accuracy in the novel epoch, and error peaks at 90 cm in the novel epoch when decoding with the familiar rate map (Fig. S5A-D). The same relationship between decoding error and lap outcome in each epoch and adapter group was maintained using either the stronger or weaker speed-tuned units (Fig. S5E-H). Our decoding results are therefore unlikely to be driven solely by units with strong speed tuning.

### Strong adapters show stronger RR spatial encoding in CA1, but relatively less in CA1 than in the subiculum

The subiculum receives direct projections from upstream CA1, which encodes both TR and RR information (Qian et al., 2025; Sosa et al., 2025). To ask whether these individual differences are already present in CA1 or are amplified in the subiculum, we collected, in a subset of mice (N = 5 strong, 6 weak adapters), CA1 unit activity from mice engaged in our task and repeated many of the above analyses (Fig. 4A). We observed units with place field dynamics that remapped relative to reward, maintained tuning relative to the track, or gained or lost fields (Fig. 4B). Sorting units with significant spatial tuning by their peak firing locations in both epochs demonstrated the presence of RR spatial units in the CA1, as expected (Fig. 4C, D). We quantified the ratios of spatial response patterns as before and observed a smaller total fraction of RR units in CA1 than in the subiculum for strong adapters, although the relative fraction of units spatially tuned in both epochs remained similar to the subiculum (Fig. 4E). Most of the CA1 units in the weak adapter group were either non-spatial or had a significant field only in the familiar epoch (Fig. 4F). We therefore focused our subsequent PVC analysis on the strong adapters only and found stronger RR than TR coding in the CA1 (Fig. 4G, H).

To compare RR coding between the subiculum and CA1, we downsampled and bootstrapped subiculum units to match either the quantity of CA1 units or the average spike rate of our CA1 dataset. RR population vector correlations were weaker in CA1 than in the downsampled subiculum (Fig. 4I). After matching for unit number, the subiculum and CA1 had similar proportions of RR units among units spatially tuned in both epochs, but the subiculum had a larger proportion of RR units among all recorded units (Fig. 4J). Thus, in strong adapters, the subiculum carried reward-relative information in a larger fraction of its population and expressed a stronger RR reference frame at the population level, even though RR units made up a similar share of units tuned in both epochs.

We repeated the Bayesian decoding of spatial position using CA1 units and observed successful decoding in both epochs, albeit with higher error and lower confidence due to lower unit counts (Fig. 4K). Quantifying these observations, decoding accuracy was better than chance in both epochs, and the strong adapters had lower decoding error (i.e., higher accuracy) than the weak adapters when decoding the novel epoch (Fig. 4L). As in the subiculum, only the strong adapter group showed decoding errors closer to 90 cm when decoding novel by familiar (Fig. 4L). To confirm a relative difference in subiculum coding accuracy, we repeated the downsampling bootstrap of units and spikes from the subiculum and re-ran the decoders. We confirmed the true subiculum decoding accuracy to be better than downsampled distributions, but the CA1 was significantly less accurate than either distribution in both epochs (Fig. 4M, N). Together, these data indicate that individual differences and reward representation were already present in CA1 (Fig. 4F, L) but were expressed more broadly and reliably in the subiculum (Fig. 4J, M, N), a valuable property for a region that broadcasts hippocampal representations to many downstream targets.

### Subiculum units are more strongly modulated by sharp wave ripples after reward shift

Given that sharp wave ripples (SPW-Rs) are implicated in memory consolidation and learning (Buzsáki, 2015) and propagate through the subiculum (Böhm et al., 2015; Imbrosci et al., 2021), we examined SPW-Rs before and after the RZ shift. We detected SPW-Rs from the pyramidal cell layer during standing periods in both epochs (Fig. 5A, Methods). Many subiculum units modulated their firing during SPW-Rs as previously described, and some changed their ripple participation depending on the epoch (Fig. 5B). We found no difference in ripple rate across groups or epochs (Fig. 5C), but the fraction of subiculum units significantly modulated by SPW-Rs rose in the novel epoch (Fig. 5D). SPW-Rs lasted longer after the reward shift in both groups (Fig. 5E), and the proportion of long duration SPW-Rs (> 100 ms), which have been associated with improved memory performance (Fernández-Ruiz et al., 2019), also increased (Fig. 5F). Lastly, we binned SPW-R rate across the track and found no difference between groups after accounting for standing time (Fig. 5G). In sum, we observed a significant increase in the fraction of units participating in SPW-R after the reward shift in both adapter groups.

Consistent pre-shift population loops in the subiculum correlate with better adaptation after the reward shift.

So far, our analyses compared the groups after the reward shift, when their licking behavior and lap outcome already differed (Figs. 1–4). To ask whether differences in subicular coding were already present before animals had to adapt, we compared population activity in the familiar epoch. In this epoch, unit yield, firing rates, the fraction of spatially tuned units, spatial information, odd-even map stability, and decoding error did not differ between groups (Fig. 1–3, Fig. S4-5). However, these measures average activity across units, epochs, or laps and do not capture how consistently the population as a whole traverses its representation of the track within individual laps. We therefore examined the low-dimensional structure of single-lap population trajectories in the familiar epoch.

For each animal, we performed principal component analysis (PCA) on the subicular population activity recorded during running in the familiar epoch and projected it onto the first three principal components (PCs). In PC1-3 space, the population activity formed a closed loop, with track position varying smoothly around it and the start and end of the track lying adjacent to each other, reflecting the circular structure of the task (Fig. 6A). Projecting individual laps onto PC1 and PC2 revealed that strong adapters displayed regular loops that were consistent from lap to lap, whereas weak adapters displayed irregular loops that varied across laps in the familiar epoch itself (Fig. 6B). Weak animals with modest chance-corrected post-shift performance fell between these two patterns.

To quantify these differences, we computed four measures of loop geometry from each animal’s pre-shift lap trajectories in PC1-2 space (Methods, Fig. S6A). First, we measured lap-to-lap consistency using the Procrustes distance between laps, which compares loop shape after removing differences in position, scale, and rotation; lower values indicate that the population traces the same loop shape on every lap. We then quantified how cleanly each lap traced a single loop using three measures: a tortuosity index (median ratio of path length to convex-hull perimeter, which equals 1 for a perfectly convex loop), far self-crossings (mean number of crossings per lap between path segments separated by at least 20% of a lap), and steps turning the loop’s way (median fraction of angular steps around the loop’s centroid that follow the loop’s overall direction of rotation). The four loop measures were correlated across animals (n = 15; Pearson |r| = 0.57-0.95). We asked whether these measures tracked each animal’s post-shift performance (rewarded laps above chance). All four measures correlated with how well animals adapted to the new reward location: animals with lower lap-to-lap distance, a lower tortuosity index, fewer far self-crossings, and a higher fraction of steps turning the loop’s way obtained more rewards after the shift (Fig. 6C). The number of units in the PCA did not differ between strong and weak adapters and did not predict post-shift performance (Fig. S4C, S6B). Similarly, the lap-to-lap consistency of pre-shift running speed and licking did not correlate with post-shift performance across animals (Fig. S6C-F), indicating that the relationship between loop geometry and adaptation is unlikely to simply reflect more stereotyped behavior in strong adapters. Together, these results show that animals whose pre-shift population trajectories were more regular and more consistent from lap to lap adapted better once the reward location was moved.

## Discussion

We investigated how the subiculum represents competing spatial reference frames when a reward is moved within a familiar environment. Many mice rapidly redirected their anticipatory licking to the novel reward zone, whereas others continued to lick at the old zone and adapted only gradually (Fig. 1). Using complementary population vector correlation (PVC; Fig. 2) and Bayesian decoding analyses (Fig. 3) of subicular activity, we found a stronger reward-relative (RR) than track-relative (TR) reference frame in strong adapters. In strong adapters, the subiculum also preserved spatial tuning across the shift in a larger fraction of units than CA1 and decoded position more accurately, even though the proportion of RR units among units that were spatially tuned in both epochs was similar in the two regions (Fig. 4). Notably, low-dimensional manifold geometry before the shift predicted behavioral success after the shift (Fig. 6), and both adapter groups showed longer sharp wave ripples (SPW-Rs) and greater SPW-R participation of subicular units after the shift (Fig. 5). Matched running speed and numbers of laps (Fig. 1E, H) argue against a purely behavioral explanation of these differences, as do consistent results from the PVCs and decoding analyses when splitting units based on their speed modulation (Figs. S4, S5).

In strong adapters, behavior and neural representations updated within a few laps of the shift (Figs. 1, 3), and decoding accuracy closely tracked lap outcome. Weak adapters, however, continued to lick at the old reward zone after the shift (Fig. 1G, J), consistent with perseveration on the familiar goal, and their subicular representations reflected this persistence. More than half of all recorded units (54.8%) were spatially tuned only in the familiar epoch, and among units that remained tuned, the largest fraction was track-relative (Fig. 2F, lower panel). Even on rewarded laps in the novel epoch, decoding error remained high (Figs. 1J, 3I), indicating that successful laps in these mice were not accompanied by an accurate subicular representation of the new reward location. Together, these observations suggest that in weak adapters the subiculum retained the familiar map and failed to build a new, goal-anchored one, rather than simply weighting the two reference frames differently. This failure may already arise upstream: most CA1 units recorded in weak adapters were also non-spatial or spatially tuned only in the familiar epoch (Fig. 4F), although this conclusion should be treated with caution given the small number of CA1 units. Finally, because repeated training or multiple shifts would likely enable weak adapters to succeed, our results apply specifically to the period around a first, novel goal update.

Strong and weak adapters did not differ in unit yield, firing rates, spatial information, PVC stability, or decoding accuracy in the familiar epoch (Figs. 2L, 3B, S4). Yet the regularity of subicular population trajectories in the familiar epoch predicted how well each animal adapted after the shift (Fig. 6), and this relationship was not explained by the lap-to-lap consistency of running or licking (Fig. S6). Several interpretations are possible: more regular trajectories may reflect more stable attractor-like dynamics, in which population activity is constrained to a low-dimensional ring that is traversed consistently on each lap (Chaudhuri et al., 2019; Rubin et al., 2019). Such a stable scaffold could make it easier to re-anchor the map to a new goal. Alternatively, regular trajectories may reflect a more consistent internal model of the task structure (Nieh et al., 2021), or greater engagement and attention, which increase place field stability (Pettit et al., 2022) and depend on reward expectation (Krishnan et al., 2022). Distinguishing these possibilities will require tracking the same populations across repeated reward shifts. Regardless of mechanism, manifold regularity provides a neural measure that predicts behavioral flexibility before it is tested.

The subiculum encodes a richer set of variables than CA1, including head direction, speed, and task-relevant information (Gauthier & Tank, 2018; Ledergerber et al., 2021; Olson et al., 2017; Poulter et al., 2020), reflected in a higher underlying dimensionality (Nakai et al., 2024). Its spatial responses have been modeled as successor representations with longer integration timescales than CA1 (Bennett et al., 2026; Poulter et al., 2020; Stachenfeld et al., 2017), a coding scheme that could preserve the learned task structure and allow rapid reuse when the goal or reward changes. Consistent with this possibility, in strong adapters, the overall fraction of RR units was larger in the subiculum than in our own, relatively limited, CA1 dataset (Fig. 4). This difference arose mainly because more subicular units retained significant spatial tuning across the shift. Rather than creating reward-relative coding *de novo*, the subiculum may therefore make the reward-relative information it receives from CA1 more reliable, preserving it in a larger fraction of units and supporting lower decoding error (Figs. 3, 4). Several features of the subicular circuit could support this. Each subicular neuron receives convergent input from many CA1 neurons, which may average out the variability of individual CA1 place fields (Witter, 2006), and subicular pyramidal neurons are interconnected by recurrent collaterals that could stabilize population activity (Harris et al., 2001; Harris & Stewart, 2001). In addition, the subiculum receives direct entorhinal input, and subicular plateau potentials, which may, like in CA1 (Bittner et al., 2015; Takahashi & Magee, 2009), depend on this input, accumulate near reward locations (Bhatia et al., 2026), providing a goal-related signal that does not rely on CA1 alone. In this sense, the subiculum may generalize better than CA1, emphasizing the learned structure of the task across changes in goal location within the same environment (Lee et al., 2018), consistent with a hypothesized longer timescale of integration (Bennett et al., 2026) and a more generalized schema of task and environment (Olson et al., 2021; Place et al., 2026). Together, these properties suggest a role for the subiculum in constructing a behaviorally relevant task representation that can be broadcast to its many downstream partners (Matsumoto et al., 2019) in a noise-robust manner, aided by its higher firing rates (Kitanishi et al., 2021; Nakai et al., 2024).

The increase in ripple duration and subicular unit participation after the reward shift (Fig. 5) may signal the change in reward location to downstream partners. SPW-Rs are implicated in offline memory consolidation (Ego-Stengel & Wilson, 2010; Girardeau et al., 2009) and in replay for learning (Foster & Wilson, 2006; Jadhav et al., 2012), whereas awake SPW-Rs do not appear to support upcoming decisions (Gillespie et al., 2021, but see Pfeiffer & Foster, 2013). This may explain why SPW-R measures did not differ between adapter groups. The subiculum projects to medial and lateral entorhinal and retrosplenial cortices, with roles in contextual memory recall and spatial working memory (Roy et al., 2017; Yanakieva et al., 2024), and subcortically to the hypothalamus, thalamic nuclei, mammillary bodies, and nucleus accumbens (Matsumoto et al., 2019). Distinct subicular populations route specific information to distinct targets; notably, accumbens-projecting units carry trajectory-specific and reward information and increase their firing during SPW-Rs (Barnstedt et al., 2024; Kitanishi et al., 2021), while distal subiculum transmits to retrosplenial cortex during SPW-Rs (Nitzan et al., 2020). The increased ripple participation we observed may therefore carry information about updated goal representations, a hypothesis that awaits analysis of subicular replay content.

Our study has several limitations: First, our experiments remain correlational; we did not test whether the subiculum is necessary for adapting to a reward shift. Inactivating the subiculum with a GABA-B receptor agonist modestly impaired spatial working memory on a delayed non-match-to-sample task (Hampson & Deadwyler, 2003), and chemogenetic inhibition of dorsal subicular outputs to retrosplenial cortex impaired T-maze alternation only when maze cues conflicted with the preceding trial (Yanakieva et al., 2024). The dorsal subiculum may therefore help resolve cue-goal conflicts during goal-directed navigation, and we predict that its disruption would impair performance on the present task. Another limitation was the head-fixed design. In two-dimensional environments, subicular units are tuned to head direction (Kitanishi et al., 2021; Ledergerber et al., 2021; Olson et al., 2017), environmental boundaries (Lever et al., 2009) and corners (Sun et al., 2024), and the contribution of these cell types to each reference frame remains to be determined. Finally, whether reward-relative units are distributed non-uniformly along the proximodistal axis of the subiculum, whose subregions differ in cell classes and projection targets (Cembrowski et al., 2018), remains a question for future work.

In conclusion, mice performing the same task differed in how quickly they adapted to a new goal, and these behavioral differences were mirrored in the subicular representation before and after the shift. Together, our findings suggest that the subiculum’s capacity to generalize hippocampal representations across changing goals may support adaptive behavior, offering a neural measure of future flexibility in healthy animals and in disease models. This is particularly relevant for Alzheimer’s disease, in which the subiculum is among the earliest hippocampal regions to experience pathology (Carlesimo et al., 2015; Davies et al., 1988; Schönheit et al., 2004).

## Supporting information

Statistical summary

## Conflict of interest statement

The authors declare no competing financial interests.

## Acknowledgments

The authors thank Drs. Mohamed Adel, Shantanu Jadhav, and Steve Van Hooser for their comments on the manuscript. Claude Code was used as an AI software tool in the development of the PCA and manifold analyses.

This work was supported by National Institutes of Health 1F32NS143954 (LKW), 5T32NS007292-38 (LKW); DP2 MH136393 (CG); The Smith Family Excellence in Research Award (CG); The Pew Foundation (CG); and the McKnight Foundation Neuroscience Scholar Award (CG). The imaging work was performed at the Brandeis Light Microscopy Core Facility (RRID:SCR_025892).

## Notes

### Competing Interest Statement

The authors have declared no competing interest.

