## Supplemental Figures for "Reward-referenced navigational encoding in the mouse subiculum supports adaptive behavior"

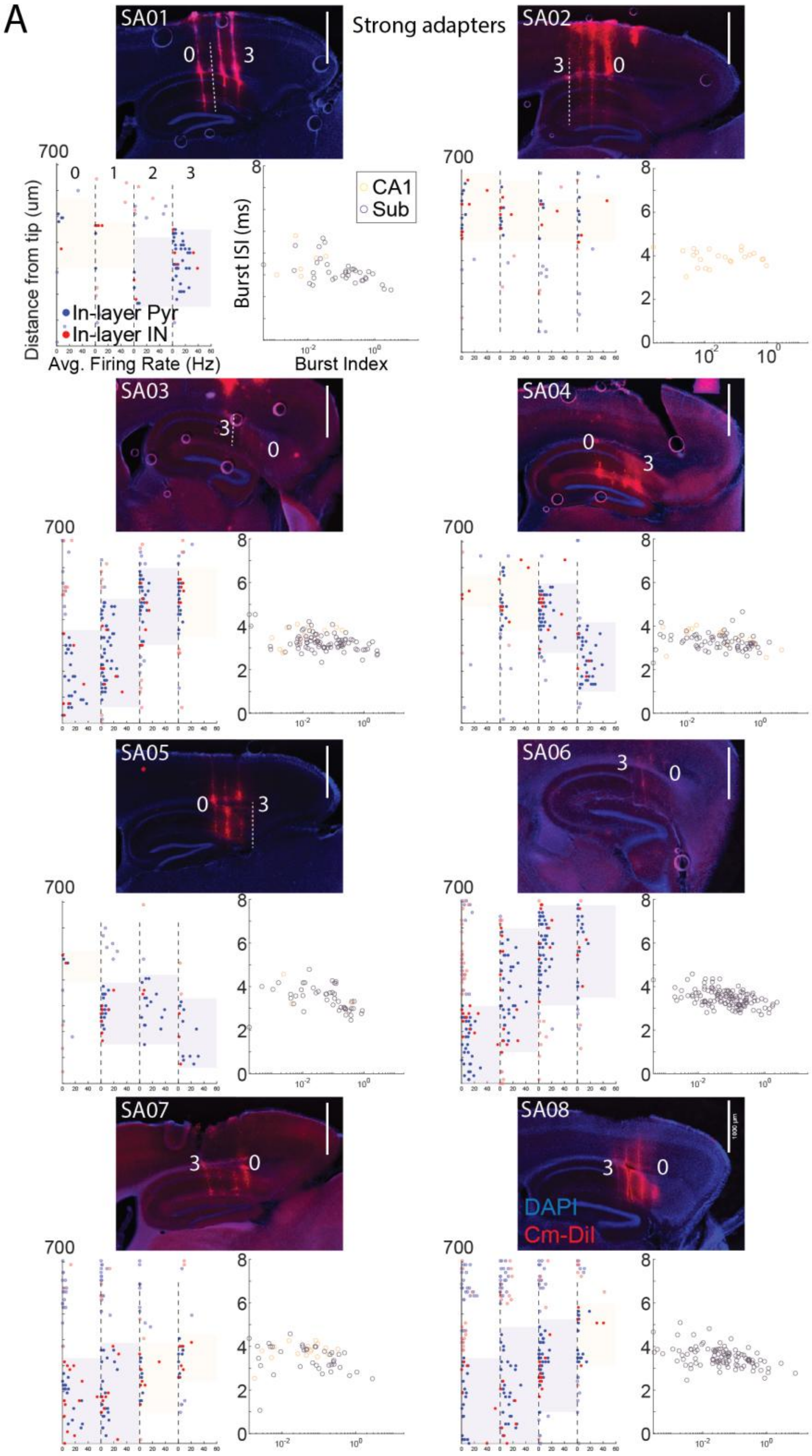


**Figure S1. Histological verification of probe targeting in strong adapters.** (Legend ontinued on the next page).

**Figure S1. Histological verification of probe targeting in strong adapters** (continued). **A)** N = 8 strong adapter mice. Left column: histological verification of probe targeting in the CA1 and the subiculum. Middle: breakdown of putative unit type, firing rate, and depth relative to the probe tip for each shank of the 4-shank silicone probe. Shaded regions indicate the putative pyramidal cell layer: yellow for CA1, purple for subiculum, and grey for other regions. Right: Log burst index (burst spikes / non-burst spikes) and inter-spike interval (ISI) during bursts for each putative pyramidal cell in the layer identified in the middle plot. Colors match the shaded regions in the middle plot. Circles/dots indicate well-isolated single units.

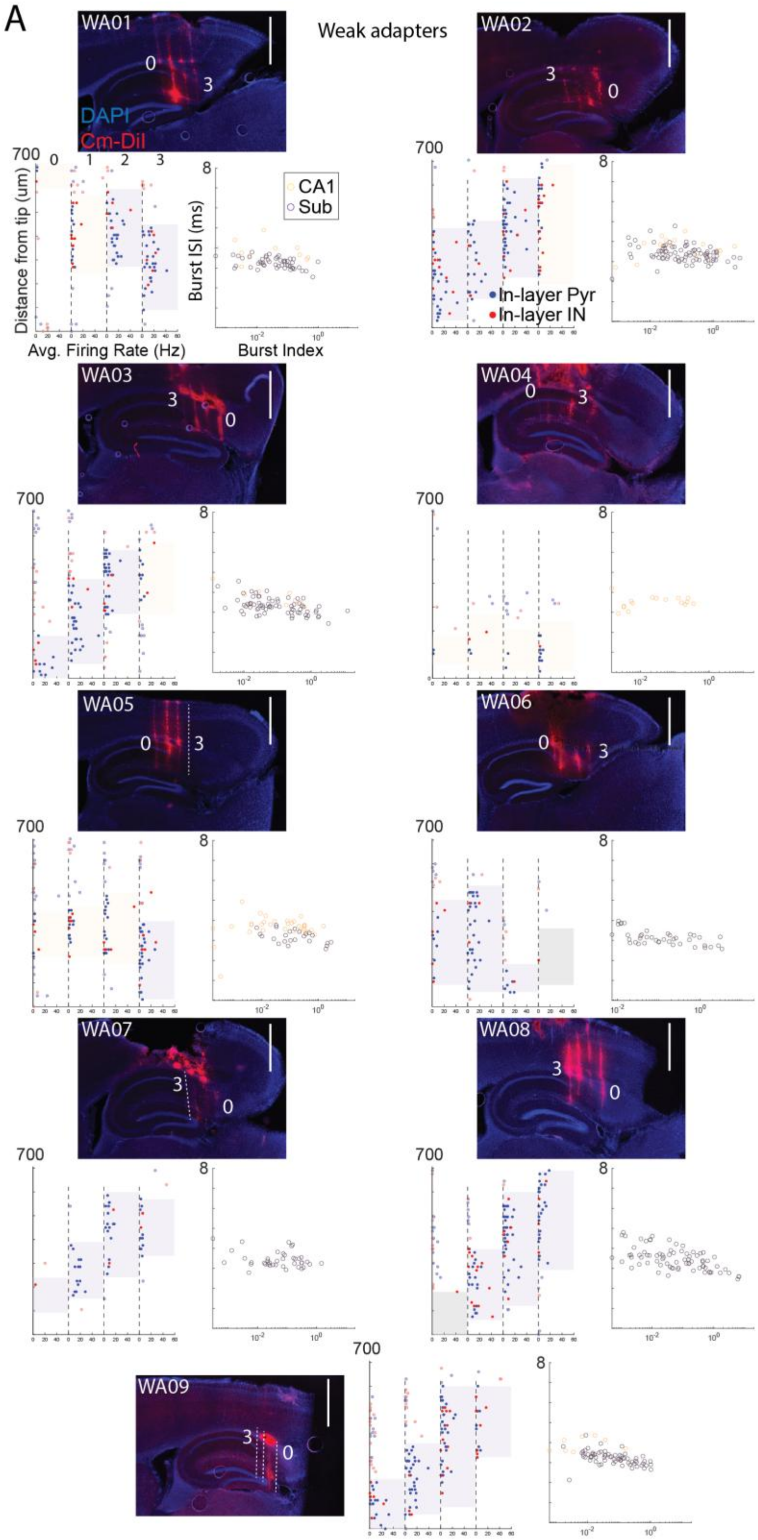


**Figure S2. Histological verification of probe targeting in weak adapters. A)** N = 9 weak adapter mice, arranged to show histology, firing rate by depth by shank, and burst index and burst ISI, as in Fig. S1.

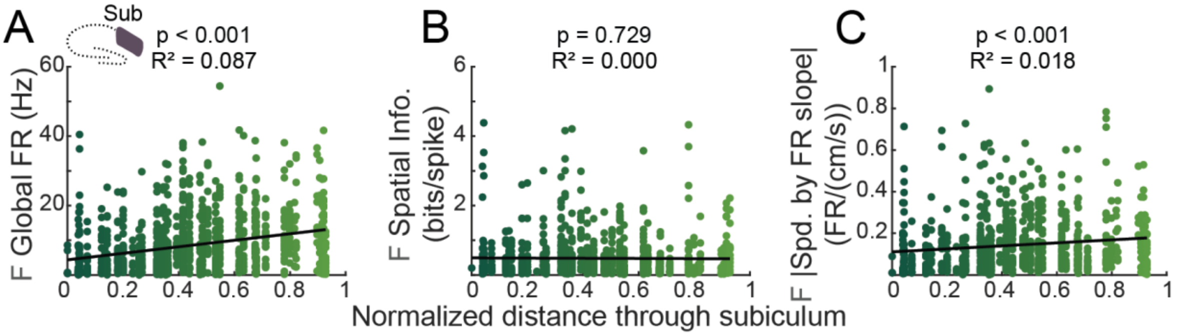


**Figure S3. Firing rate and speed tuning, but not spatial information, correlate with the subiculum’s proximal-distal axis. A-C)** Global (standing and running combined) firing rate (A) and absolute speed tuning slope in significantly speed-modulated units (C) increased towards distal subiculum. Spatial information in spatially-tuned units (B) did not. Only data from the familiar epoch were used. Each dot represents a subiculum unit, and the color gradient indicates distance through subiculum. Detailed statistical information is listed in Supplemental Table 1.

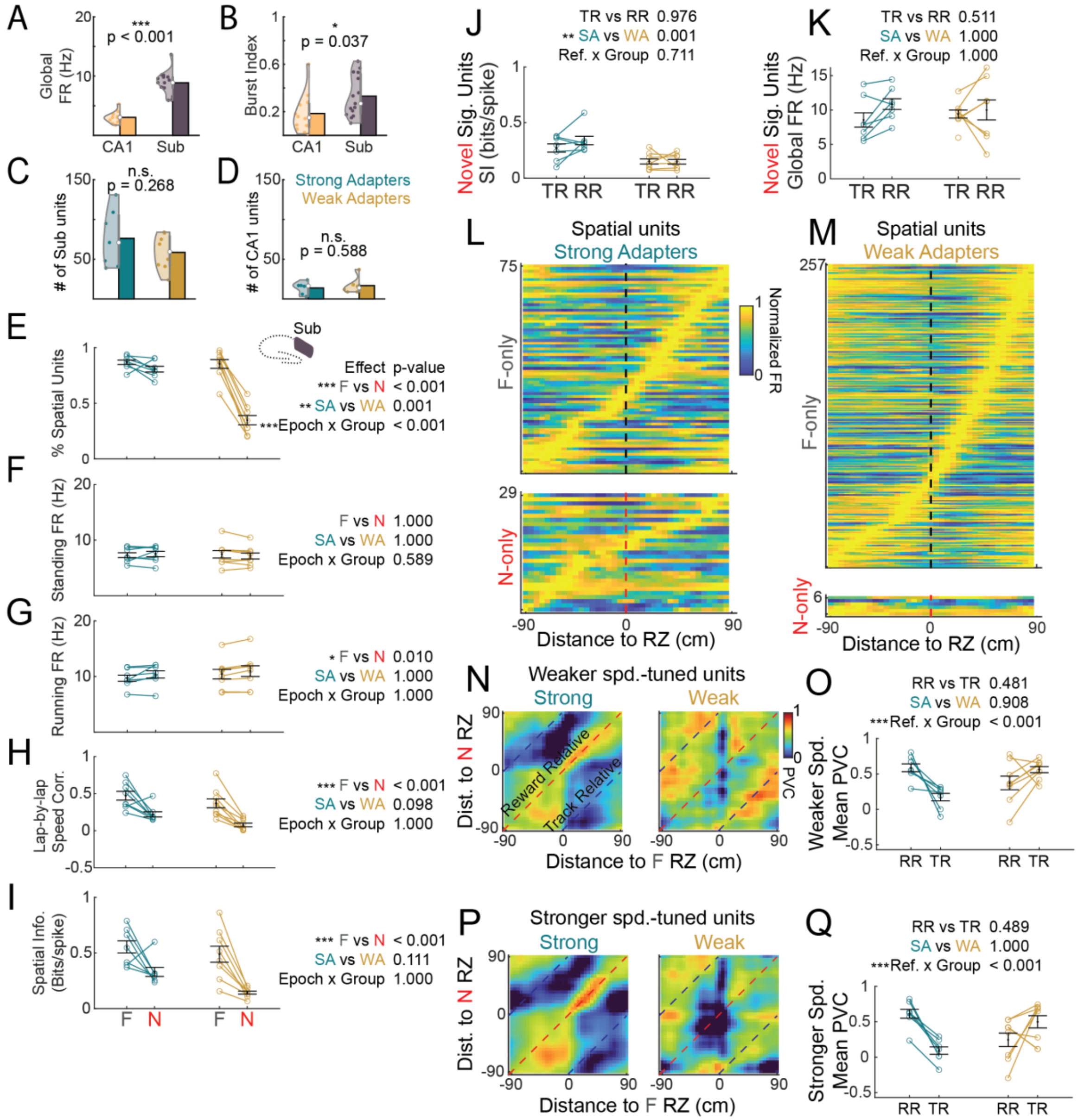


**Supplemental Figure 4. Single-unit parameters are matched across adapter groups before shift, and speed tuning does not impact reference frame encoding.** **A-B)** Subiculum has a higher global (standing and running combined) firing rate (A) and burst index (B) than CA1. **C-D)** Similar numbers of subiculum (C) and CA1 (D) units were recorded in the strong and weak adapter groups. **E)** The percentage of units with significant spatial tuning differed by adapter group and epoch and showed a significant interaction. **F-G)** Standing (F) and running (G) firing rates were matched between groups, with a 0.3 Hz increase in running FR in the novel epoch. **H)** Lap-by-lap speed correlation differs by epoch, but not by adapter group. **I)** Spatial information in all subiculum units with significant spatial tuning drops equally in both adapter groups after the reward shift. **J-K)** Spatial information (J), but not global FR (K), differs in weak adapter TR and RR units. **L-M)** Top: Normalized, lap-averaged spatial firing rate of strong adapter (L) or weak adapter (M) units with significant tuning in the familiar epoch (top) or novel epoch (bottom) only. **N)** PVCs for strong (left) and weak (right) adapters using only weaker speed (spd.)-tuned units. **O)** Strong adapter weaker speed-tuned units utilize a stronger RR reference than weak adapters. **P-Q)** Same as N-O but for stronger speed-tuned units. All differences in N-Q match the full dataset. Circles indicate individual mice ($N = 7$ strong; 8 weak adapters). Error bars indicate S.E.M. Detailed statistical information is listed in Supplemental Table 1.

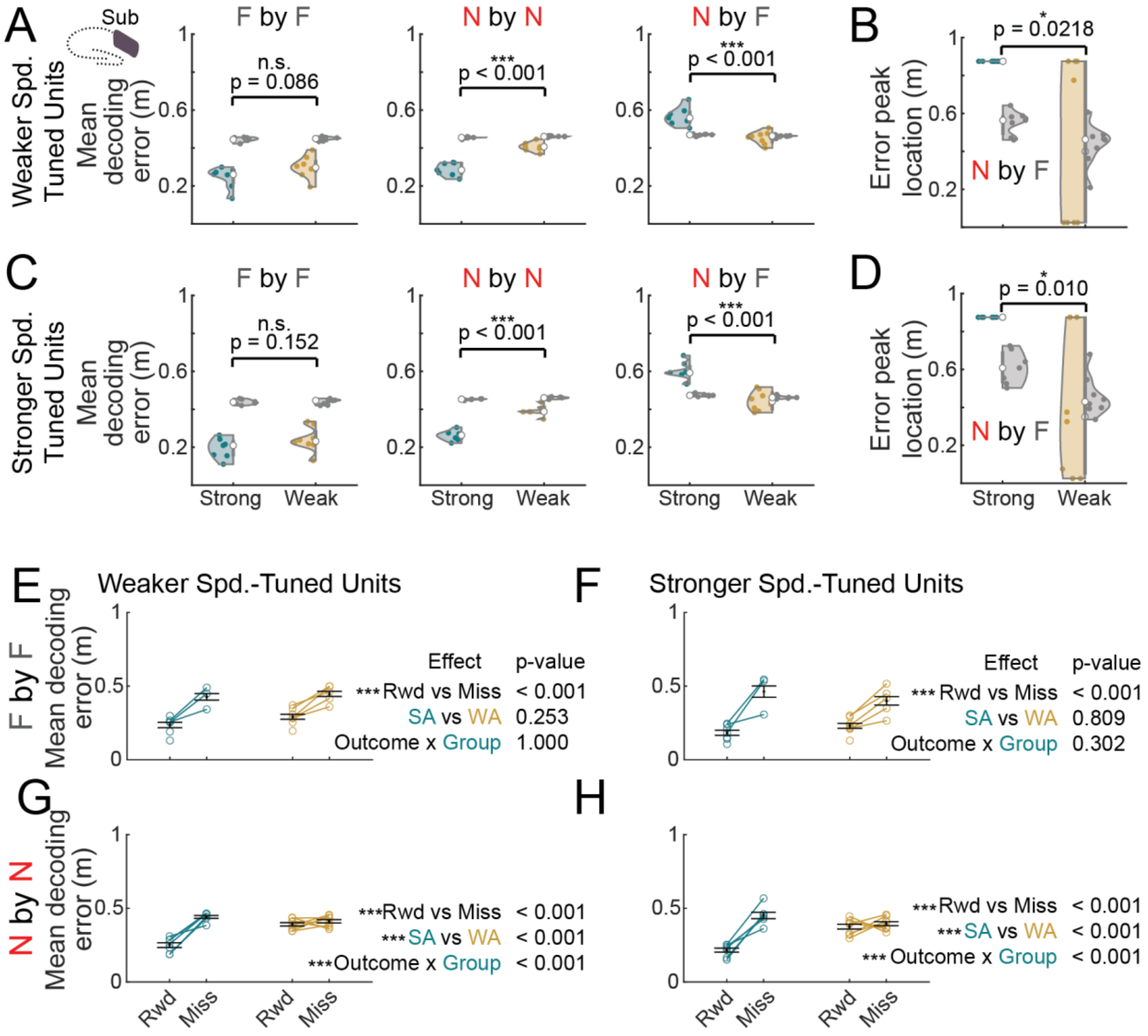



**Supplemental Figure 5. Decoding results are independent of speed tuning. A)** Mean decoding error for each adapter group in the F by F, N by N, and N by F decoders using only weaker speed (spd.)-tuned units (see Methods). Gray distributions represent shuffle chance. **B)** Error location distribution peak in the N by F decoding with only weaker speed-tuned units. **C-D)** Same as A-B but for stronger speed-tuned units. **E-F)** F by F decoding differs based on reward outcome in both groups when using only weaker (left) or stronger (right) speed-tuned units to decode. **G-H)** Same as E-F but for N by N decoding. Circles indicate individual mice (N = 7 strong; 8 weak adapters). All differences match the full dataset. Error bars indicate S.E.M. Detailed statistical information is listed in Supplemental Table 1.

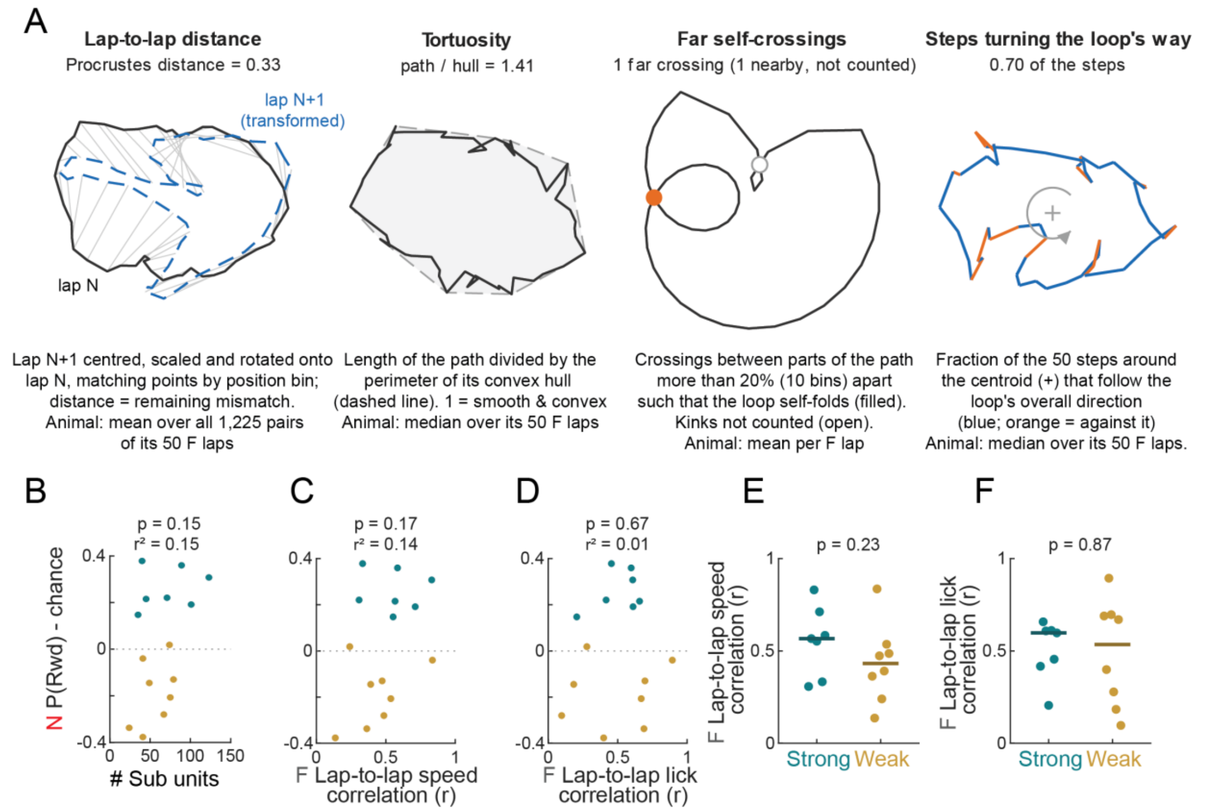



**Figure S6. Familiar epoch lap-by-lap behavior correlations do not explain differences in pre-shift manifold geometry. A)** Graphical depiction and descriptions of the manifold analysis metrics used in Fig. 6. **B-D)** The number of recorded subiculum units (B), familiar (F) epoch lap-by-lap speed correlation (C), and lick correlations (D) do not correlate with post-shift reward probability. **E-F)** Lap-by-lap speed (E) and lick (F) correlation in the familiar epoch do not differ between groups. Circles indicate individual mice (N = 7 strong; 8 weak adapters). Detailed statistical information is listed in Supplemental Table 1.
