## Supplementary material for "Reward-referenced navigational encoding in the mouse subiculum supports adaptive behavior": Statistical summary

| fig | panel | comparison | test type | test_stat | bonferroni-corrected p | raw_p | lme_coef | dof | n_shuffles |
|---|---|---|---|---|---|---|---|---|---|
| 1 | D | strong vs weak adapter pre-RZ F lick rate | t-test | 3.5374 | | 0.003 | | 15 | |
| | | strong vs weak adapter pre-RZ N lick rate | t-test | 5.1842 | | 1.11E-04 | | 15 | |
| | E | strong vs weak adapter pre-RZ F velocity | t-test | -0.4923 | | 0.6296 | | 15 | |
| | | strong vs weak adapter pre-RZ N velocity | t-test | -0.4269 | | 0.6755 | | 15 | |
| | F | P(Rwd)-chance familiar vs novel by group | linear mixed model | | | | | | |
| | | intercept | | 5.7579804 | 1.10E-05 | 2.75E-06 | 0.2278276 | 30 | |
| | | main effect F vs N | | 5.0892829 | 7.24E-05 | 1.81E-05 | 0.1902638 | 30 | |
| | | main effect strong vs weak adapter | | 1.9437741 | 0.2454195 | 0.06135487 | 0.0769099 | 30 | |
| | | interaction F vs strong adapter | | -3.507172 | 0.0057958 | 0.00144894 | -0.131116 | 30 | |
| | G | LDI familiar vs novel by group | linear mixed model | | | | | | |
| | | intercept | | 6.2113879 | 3.09E-06 | 7.73E-07 | 0.2411047 | 30 | |
| | | main effect F vs N | | 13.338491 | 1.52E-13 | 3.80E-14 | 0.3726904 | 30 | |
| | | main effect strong vs weak adapter | | -2.620575 | 0.0545802 | 0.01364504 | -0.101722 | 30 | |
| | | interaction F vs strong adapter | | 3.6051181 | 0.0044631 | 0.00111578 | 0.1007305 | 30 | |
| | H | # Laps familiar vs novel by group | linear mixed model | | | | | | |
| | | intercept | | 29.237546 | 5.28E-23 | 1.32E-23 | 69.298611 | 30 | |
| | | main effect F vs N | | -2.130007 | 0.1659529 | 0.04148822 | -4.583333 | 30 | |
| | | main effect strong vs weak adapter | | -0.600631 | 1 | 0.55259683 | -1.423611 | 30 | |
| | | interaction F vs strong adapter | | 0.2710918 | 1 | 0.78817704 | 0.5833333 | 30 | |
| | I | LDI F lap outcome reward vs miss by group | linear mixed model | | | | | | |
| | | intercept | | 8.8430333 | 4.30E-08 | 1.08E-08 | 0.6005786 | 22 | |
| | | main effect reward vs miss | | -0.160116 | 1 | 0.87425089 | -0.005849 | 22 | |
| | | main effect strong vs weak adapter | | -0.508656 | 1 | 0.61605669 | -0.034546 | 22 | |
| | | interaction reward vs strong adapter | | 1.2048122 | 0.9643078 | 0.24107695 | 0.0440114 | 22 | |
| | J | LDI N lap outcome reward vs miss by group | linear mixed model | | | | | | |
| | | intercept | | -1.552442 | 0.5256114 | 0.13140286 | -0.074758 | 29 | |
| | | main effect reward vs miss | | -6.33642 | 2.54E-06 | 6.36E-07 | -0.272702 | 29 | |
| | | main effect strong vs weak adapter | | -2.480786 | 0.076623 | 0.01915574 | -0.119463 | 29 | |
| | | interaction reward vs strong adapter | | 0.7416388 | 1 | 0.46427041 | 0.0319181 | 29 | |
| 2 | G | Ratio Reward vs Track Relative out of all Sub. units by group | linear mixed model | | | | | | |
| | | intercept | | 13.286058 | 1.70E-12 | 4.25E-13 | 0.2052719 | 26 | |
| | | main effect RR vs TR | | -4.29229 | 0.0008696 | 0.00021741 | -0.066317 | 26 | |
| | | main effect strong vs weak adapter | | 5.5642472 | 3.05E-05 | 7.63E-06 | 0.0859686 | 26 | |
| | | interaction RR vs strong adapter | | -6.564827 | 2.33E-06 | 5.83E-07 | -0.101428 | 26 | |

| | | | | | | | | |
|---|---|---|---|---|---|---|---|---|
| | K | PVC Reward vs Track Relative by group | linear mixed model | | | | | |
| | | intercept | | 11.71316 | 2.86E-11 | 7.15E-12 | 0.3975706 | 26 |
| | | main effect RR vs TR | | -1.753634 | 0.3651058 | 0.0913 | -0.059522 | 26 |
| | | main effect strong vs weak adapter | | -0.324395 | 1 | 0.74823427 | -0.011011 | 26 |
| | | interaction RR vs strong adapter | | -4.986454 | 0.0001393 | 3.48E-05 | -0.169251 | 26 |
| | L | ID-line avg. PVC on Odd vs Even laps in F vs N epoch by group | linear mixed model | | | | | |
| | | intercept | | 71.28484 | 9.58E-31 | 2.39E-31 | 0.8047673 | 26 |
| | | main effect F vs N | | 5.5544273 | 3.13E-05 | 7.83E-06 | 0.037378 | 26 |
| | | main effect strong vs weak adapter | | 3.2056795 | 1.42E-02 | 3.55E-03 | 0.0361904 | 26 |
| | | interaction N vs weak adapter | | -3.157748 | 0.0159988 | 0.00399969 | -0.02125 | 26 |
| 3 | B | F by F decode error Strong vs chance | paired t-t | -14.2905 | | 6.75E-09 | | 12 |
| | | F by F decode error Weak vs chance | paired t-t | -8.7829 | | 4.54E-07 | | 14 |
| | | F by F decode error Strong vs weak | t-test | -1.5799 | | 0.1381 | | 13 |
| | | N by N decode error Strong vs chance | paired t-t | -15.7634 | | 2.20E-09 | | 12 |
| | | N by N decode error Weak vs chance | paired t-t | -9.1085 | | 2.93E-07 | | 14 |
| | | N by N decode error Strong vs weak | t-test | -9.1512 | | 4.98E-07 | | 13 |
| | | N by F decode error Strong vs chance | paired t-t | 6.795 | | 1.92E-05 | | 12 |
| | | N by F decode error Weak vs chance | paired t-t | -0.9737 | | 0.3467 | | 14 |
| | | N by F decode error Strong vs weak | t-test | 5.9894 | | 4.52E-05 | | 13 |
| | C | N by F decode error location Strong vs chance | paired t-t | 9.6852 | | 5.05E-07 | | 12 |
| | | N by F decode error location Weak vs chance | paired t-t | -0.3078 | | 0.7628 | | 14 |
| | | N by F decode error location Strong vs weak | t-test | 2.9154 | | 0.012 | | 13 |
| | D | F lap vs P(Post), strong adapter | linear reg | 6.6019 | | 3.00E-08 | 8.54E-04 | 48 |
| | | N lap vs P(Post), strong adapter | linear reg | 1.6709 | | 0.1013 | 2.30E-04 | 48 |
| | E | F lap vs P(Post), weak adapter | linear reg | 1.6205 | | 0.1117 | 2.29E-04 | 48 |
| | | N lap vs P(Post), weak adapter | linear reg | 4.6213 | | 2.89E-05 | 0.0013 | 48 |
| | F | F by F lap decode error vs LDI, strong adapter | linear reg | -11.7879 | | 3.4238E-27 | -0.1135 | 346 |
| | | F by F lap decode error vs LDI, weak adapter | linear reg | -6.3547 | | 5.82E-10 | 0.0703 | 391 |
| | G | N by N lap decode error vs LDI, strong adapter | linear reg | 5.6569 | | 3.47E-08 | -0.0618 | 314 |
| | | N by N lap decode error vs LDI, weak adapter | linear reg | -0.655 | | 0.513 | -0.0055 | 272 |
| | H | F by F lap outcome vs decode error | linear mixed model | | | | | |
| | | intercept | | 7.1823838 | 3.20E-06 | 8.00E-07 | 0.1703399 | 19 |

| | | | | | | | | | |
|---|---|---|---|---|---|---|---|---|---|
| | | main effect rewarded vs miss | | 6.6484139 | 9.32E-06 | 2.33E-06 | 0.2688461 | 19 | |
| | | main effect strong vs weak adapter | | 1.4551023 | 0.6478575 | 0.16196437 | 0.0472544 | 19 | |
| | | interaction miss vs weak adapter | | -1.668313 | 0.4466 | 0.11165001 | -0.086977 | 19 | |
| | I | N by N lap outcome vs decode error | linear mixed model | | | | | | |
| | | intercept | | 11.332519 | 9.70E-11 | 2.42E-11 | 0.2009447 | 25 | |
| | | main effect rewarded vs miss | | 9.3718828 | 4.67E-09 | 1.17E-09 | 0.2446093 | 25 | |
| | | main effect strong vs weak adapter | | 6.5597039 | 2.86E-06 | 7.16E-07 | 0.1592703 | 25 | |
| | | interaction miss vs weak adapter | | -6.070585 | 9.66E-06 | 2.42E-06 | -0.213029 | 25 | |
| 4 | H | Strong adapter CA1 PVC RR vs TR | paired t-t | 3.6762 | | 0.0213 | | 4 | |
| | I | True subiculum vs Spike downsampled RR Ratio | permutation test | | 1 | 0.503 | | | 250 |
| | | True subiculum vs Unit downsampled RR Ratio | permutation test | | 0 | 0 | | | 1000 |
| | | True CA1 vs Spike downsampled RR Ratio | permutation test | | 0.028 | 0.007 | | | 250 |
| | | True CA1 vs Unit downsampled RR Ratio | permutation test | | 0 | 0 | | | 1000 |
| | J | True subiculum vs Spike downsampled RR PVC | permutation test | | 0.508 | 0.127 | | | 250 |
| | | True subiculum vs Unit downsampled RR PVC | permutation test | | 1 | 0.996 | | | 1000 |
| | | True CA1 vs Spike downsampled RR PVC | permutation test | | 0 | 0 | | | 250 |
| | | True CA1 vs Unit downsampled RR PVC | permutation test | | 0 | 0 | | | 1000 |
| | L | F by F decode error CA1 Strong vs chance | paired t-t | -4.8876 | | 6.35E-04 | | 10 | |
| | | F by F decode error CA1 Weak vs chance | paired t-t | -8.6873 | | 5.68E-06 | | 10 | |
| | | F by F decode error CA1 Strong vs weak | t-test | -0.5447 | | 0.5979 | | 10 | |
| | | N by N decode error CA1 Strong vs chance | paired t-t | -4.4252 | | 0.0013 | | 10 | |
| | | N by N decode error CA1 Weak vs chance | paired t-t | -8.0477 | | 1.12E-05 | | 10 | |
| | | N by N decode error CA1 Strong vs weak | t-test | -2.5399 | | 0.0294 | | 10 | |
| | | N by F decode error CA1 Strong vs chance | paired t-t | 5.6694 | | 2.07E-04 | | 10 | |
| | | N by F decode error CA1 Weak vs chance | paired t-t | 0.2779 | | 0.7867 | | 10 | |
| | | N by F decode error CA1 Strong vs weak | t-test | 3.9947 | | 0.0025 | | 10 | |
| | M | True subiculum vs Spike downsampled F by F Error | permutation test | | 0 | 0 | | | 100 |
| | | True subiculum vs Unit downsampled F by F Error | permutation test | | 0 | 0 | | | 100 |
| | | True CA1 vs Spike downsampled F by F Error | permutation test | | 0 | 0 | | | 100 |

| | | | | | | | | | |
|---|---|---|---|---|---|---|---|---|---|
| | | True CA1 vs Unit downsampled F by F Error | permutation test | | 0 | 0 | | | 100 |
| | N | True subiculum vs Spike downsampled N by N Error | permutation test | | 0 | 0 | | | 100 |
| | | True subiculum vs Unit downsampled N by N Error | permutation test | | 0 | 0 | | | 100 |
| | | True CA1 vs Spike downsampled N by N Error | permutation test | | 0 | 0 | | | 100 |
| | | True CA1 vs Unit downsampled N by N Error | permutation test | | 0 | 0 | | | 100 |
| 5 | C | SPW-R rate (Hz) | linear mixed model | | | | | | |
| | | intercept | | 3.2763985 | 0.0119168 | 0.0029792 | 0.4537977 | 26 | |
| | | main effect familiar vs novel | | -0.012237 | 1 | 0.99033016 | -0.001072 | 26 | |
| | | main effect strong vs weak adapter | | 0.3835785 | 1 | 0.70440963 | 0.0727479 | 26 | |
| | | interaction novel vs weak adapter | | -0.198862 | 1 | 0.84391787 | -0.023856 | 26 | |
| | D | p(SPW-R modulated) | linear mixed model | | | | | | |
| | | intercept | | 1.6422271 | 0.4503393 | 0.11258482 | 0.1565528 | 26 | |
| | | main effect familiar vs novel | | 2.6012757 | 0.0604992 | 0.0151248 | 0.1900865 | 26 | |
| | | main effect strong vs weak adapter | | 1.3381009 | 0.7697983 | 0.19244957 | 0.1746695 | 26 | |
| | | interaction novel vs weak adapter | | 0.1457698 | 1 | 0.88522737 | 0.0145859 | 26 | |
| | E | SPW-R duration (ms) | linear mixed model | | | | | | |
| | | intercept | | 6.8620326 | 1.11E-06 | 2.77E-07 | 54.63633 | 26 | |
| | | main effect familiar vs novel | | 4.1067923 | 0.0014148 | 0.00035369 | 15.861605 | 26 | |
| | | main effect strong vs weak adapter | | 0.4969356 | 1 | 0.62341048 | 5.4178818 | 26 | |
| | | interaction novel vs weak adapter | | -0.815743 | 1 | 0.42205777 | -4.314181 | 26 | |
| | F | P(SPW-R > 100 ms) | linear mixed model | | | | | | |
| | | intercept | | 1.9790289 | 0.2339798 | 0.05849495 | 0.1838096 | 26 | |
| | | main effect familiar vs novel | | 2.7740074 | 0.040447 | 0.01011175 | 0.1886498 | 26 | |
| | | main effect strong vs weak adapter | | 1.3236874 | 0.7885135 | 0.19712837 | 0.1683457 | 26 | |
| | | interaction novel vs weak adapter | | 0.0785864 | 1 | 0.93796329 | 0.0073181 | 26 | |
| | G | SPW-R rate in F reward zone | t-test | -0.4125 | | 0.6867 | | 13 | |
| | | SPW-R rate in N reward zone | t-test | -1.3219 | | 0.209 | | 13 | |
| 6 | D | lap-lap procrustes vs P(reward) - chance | Pearson c[illegible] | -2.32 | | 0.037 | -0.95 | 13 | |
| | | tortuosity vs P(reward) - chance | Pearson c[illegible] | -3.07 | | 0.009 | -1.11 | 13 | |
| | | far self-crossings vs P(reward) - chance | Pearson c[illegible] | -3.03 | | 0.01 | -0.165 | 13 | |
| | | steps turning loop's way vs P(reward) - chance | Pearson c[illegible] | 3 | | 0.01 | 1.64 | 13 | |
| S3 | A | global firing rate vs proximal-distal position | linear reg[illegible] | 9.7472 | | 1.66E-21 | 9.3829 | 1001 | |
| | B | spatial information rate vs proximal-distal position | linear reg[illegible] | -0.3464 | | 0.7291 | -0.0276 | 873 | |

| | | | | | | | | |
|---|---|---|---|---|---|---|---|---|
| | C | absolute velocity tuning slope vs proximal-distal position | linear reg | 3.6979 | | 2.33E-04 | 0.0722 | 756 |
| S4 | A | global firing rate CA1 vs subiculum | t-test | -9.4207 | | 1.05E-09 | | 25 |
| | B | burst index CA1 vs subiculum | t-test | -2.2083 | | 0.0366 | | 25 |
| | C | number of subiculum units weak vs strong | t-test | 1.1564 | | 0.2683 | | 13 |
| | D | number of CA1 units weak vs strong | t-test | -0.5598 | | 0.588 | | 10 |
| | E | Ratio of Spatial units by epoch and adapter group | linear mixed model | | | | | |
| | | intercept | | 32.294648 | 6.54E-22 | 1.63E-22 | 0.7189982 | 26 |
| | | main effect familiar vs novel | | 11.029633 | 1.06E-10 | 2.65E-11 | 0.1418365 | 26 |
| | | main effect strong vs weak adapter | | 5.3305972 | 5.63E-05 | 1.41E-05 | 0.1186788 | 26 |
| | | interaction novel vs weak adapter | | -8.643139 | 1.61E-08 | 4.03E-09 | -0.111147 | 26 |
| | F | Standing FR by epoch and adapter group | linear mixed model | | | | | |
| | | intercept | | 18.094989 | 1.19E-15 | 2.97E-16 | 7.3452998 | 26 |
| | | main effect familiar vs novel | | 0.275404 | 1 | 0.78518284 | 0.0232692 | 26 |
| | | main effect strong vs weak adapter | | 0.1218928 | 1 | 0.90392113 | 0.04948 | 26 |
| | | interaction novel vs weak adapter | | -1.494233 | 0.588613 | 0.14715324 | -0.12625 | 26 |
| | G | Running FR by epoch and adapter group | linear mixed model | | | | | |
| | | intercept | | 17.585441 | 2.36E-15 | 5.91E-16 | 10.367438 | 26 |
| | | main effect familiar vs novel | | -3.358896 | 0.009692 | 0.002423 | -0.306522 | 26 |
| | | main effect strong vs weak adapter | | -0.568305 | 1 | 0.57470402 | -0.335042 | 26 |
| | | interaction novel vs weak adapter | | -0.380794 | 1 | 0.70644978 | -0.03475 | 26 |
| | H | Lap-by-lap avg. speed corr. by epoch and adapter group | linear mixed model | | | | | |
| | | intercept | | 10.931601 | 2.21E-11 | 5.52E-12 | 0.2833709 | 30 |
| | | main effect familiar vs novel | | 6.4359678 | 1.66E-06 | 4.15E-07 | 0.1355811 | 30 |
| | | main effect strong vs weak adapter | | 2.37039 | 0.0975783 | 0.02439457 | 0.0614457 | 30 |
| | | interaction novel vs weak adapter | | -0.462351 | 1 | 0.64716563 | -0.00974 | 30 |
| | I | Spatial info. of sig. spatial units by epoch and adapter group | linear mixed model | | | | | |
| | | intercept | | 13.992171 | 5.19E-13 | 1.30E-13 | 0.3787076 | 26 |
| | | main effect familiar vs novel | | 5.3685574 | 5.10E-05 | 1.27E-05 | 0.1425733 | 26 |
| | | main effect strong vs weak adapter | | 2.3305863 | 0.111212 | 0.02780299 | 0.0630789 | 26 |
| | | interaction novel vs weak adapter | | -1.127491 | 1 | 0.26983302 | -0.029943 | 26 |
| | J | Spatial info. by unit ref. frame (RR/TR) and adapter group | linear mixed model | | | | | |
| | | intercept | | 12.130538 | 2.28E-11 | 5.69E-12 | 0.2260641 | 25 |
| | | main effect familiar vs novel | | -1.193021 | 0.9762442 | 0.24406106 | -0.015505 | 25 |

| | | | | | | | | |
|---|---|---|---|---|---|---|---|---|
| | | main effect strong vs weak adapter | | 4.2234614 | 0.0011144 | 0.0002786 | 0.0787082 | 25 |
| | | interaction novel vs weak adapter | | -1.387153 | 0.7105554 | 0.17763885 | -0.018029 | 25 |
| | K | Global FR by unit ref. frame (RR/TR) and adapter group | linear mixed model | | | | | |
| | | intercept | | 14.957198 | 2.24E-13 | 5.59E-14 | 9.6547688 | 25 |
| | | main effect familiar vs novel | | -1.574948 | 0.5113595 | 0.12783988 | -0.677107 | 25 |
| | | main effect strong vs weak adapter | | 0.0772541 | 1 | 0.93903637 | 0.049867 | 25 |
| | | interaction novel vs weak adapter | | -1.100105 | 1 | 0.2817672 | -0.472961 | 25 |
| | O | Weaker velocity tuning PVC by reference frame | linear mixed model | | | | | |
| | | intercept | | 11.974349 | 1.76E-11 | 4.40E-12 | 0.423469 | 26 |
| | | main effect RR vs TR | | -1.606273 | 0.4811705 | 0.12029262 | -0.056805 | 26 |
| | | main effect strong vs weak adapter | | -1.237702 | 0.9075502 | 0.22688756 | -0.043771 | 26 |
| | | interaction TR vs weak adapter | | -4.249223 | 0.0009738 | 0.00024346 | -0.150272 | 26 |
| | Q | Stronger velocity tuning PVC by reference frame | linear mixed model | | | | | |
| | | intercept | | 8.6868213 | 1.46E-08 | 3.65E-09 | 0.3624154 | 26 |
| | | main effect RR vs TR | | -1.597776 | 0.4887067 | 0.12217667 | -0.066659 | 26 |
| | | main effect strong vs weak adapter | | -0.225229 | 1 | 0.823562 | -0.009397 | 26 |
| | | interaction TR vs weak adapter | | -4.640241 | 0.0003475 | 8.69E-05 | -0.193591 | 26 |
| S5 | A | Weaker Vel. F by F decode error Strong vs chance | [illegible]ired t-test | -1.8588 | | 0.0858 | | 12 |
| | | Weaker Vel. F by F decode error Weak vs chance | [illegible]ired t-test | -9.0601 | | 1.03E-06 | | 14 |
| | | Weaker Vel. F by F decode error Strong vs weak | t-test | -7.1263 | | 5.12E-06 | | 13 |
| | | Weaker Vel. N by N decode error Strong vs chance | [illegible]ired t-test | -12.5473 | | 2.94E-08 | | 12 |
| | | Weaker Vel. N by N decode error Weak vs chance | [illegible]ired t-test | -6.3183 | | 1.90E-05 | | 14 |
| | | Weaker Vel. N by N decode error Strong vs weak | t-test | -7.8958 | | 2.58E-06 | | 13 |
| | | Weaker Vel. N by F decode error Strong vs chance | [illegible]ired t-test | 5.2249 | | 2.13E-04 | | 12 |
| | | Weaker Vel. N by F decode error Weak vs chance | [illegible]ired t-test | -0.6718 | | 0.5127 | | 14 |
| | | Weaker Vel. N by F decode error Strong vs weak | t-test | 5.2592 | | 1.54E-04 | | 13 |
| | B | Weaker Vel. N by F decode error location Strong vs chance | [illegible]ired t-test | 11.8587 | | 5.52E-08 | | 12 |
| | | Weaker Vel. N by F decode error location Weak vs chance | [illegible]ired t-test | -0.0041 | | 0.9968 | | 14 |
| | | Weaker Vel. N by F decode error location Strong vs weak | t-test | 0.0218 | | 2.6052 | | 13 |
| | C | Stronger Vel. F by F decode error Strong vs chance | [illegible]ired t-test | -11.5756 | | 7.22E-08 | | 12 |
| | | Stronger Vel. F by F decode error Weak vs chance | [illegible]ired t-test | -8.4511 | | 7.19E-07 | | 14 |

| | | | | | | | | |
|---|---|---|---|---|---|---|---|---|
| | | Stronger Vel. F by F decode error Strong vs weak | t-test | -1.5211 | | 0.1522 | | 13 |
| | | Stronger Vel. N by N decode error Strong vs chance | [illegible]ired t-test | -18.6609 | | 3.13E-10 | | 12 |
| | | Stronger Vel. N by N decode error Weak vs chance | [illegible]ired t-test | -7.3884 | | 3.41E-06 | | 14 |
| | | Stronger Vel. N by N decode error Strong vs weak | t-test | -9.7784 | | 2.33E-07 | | 13 |
| | | Stronger Vel. N by F decode error Strong vs chance | [illegible]ired t-test | 7.0811 | | 1.28E-05 | | 12 |
| | | Stronger Vel. N by F decode error Weak vs chance | [illegible]ired t-test | -1.0346 | | 0.3184 | | 14 |
| | | Stronger Vel. N by F decode error Strong vs weak | t-test | 6.1522 | | 3.48E-05 | | 13 |
| | D | Stronger Vel. N by F decode error location Strong vs chance | [illegible]ired t-test | 7.4303 | | 7.94E-06 | | 12 |
| | | Stronger Vel. N by F decode error location Weak vs chance | [illegible]ired t-test | -0.192 | | 0.8505 | | 14 |
| | | Stronger Vel. N by F decode error location Strong vs weak | t-test | 2.9996 | | 0.0102 | | 13 |
| | E | Weaker Vel. F by F lap outcome vs decode error | linear mixed model | | | | | |
| | | intercept | | 11.463726 | 2.23E-09 | 5.59E-10 | 0.235314 | 19 |
| | | main effect rewarded vs miss | | 6.0450202 | 3.26E-05 | 8.16E-06 | 0.1800255 | 19 |
| | | main effect strong vs weak adapter | | 1.9736731 | 0.2525655 | 0.06314137 | 0.0554751 | 19 |
| | | interaction miss vs weak adapter | | -0.924509 | 1 | 0.36681511 | -0.035226 | 19 |
| | F | Stronger Vel. F by F lap outcome vs decode error | linear mixed model | | | | | |
| | | intercept | | 6.9994916 | 4.59E-06 | 1.15E-06 | 0.1822941 | 19 |
| | | main effect rewarded vs miss | | 6.2096992 | 2.31E-05 | 5.77E-06 | 0.2706612 | 19 |
| | | main effect strong vs weak adapter | | 1.3207152 | 0.8091369 | 0.20228423 | 0.0470995 | 19 |
| | | interaction miss vs weak adapter | | -1.880028 | 0.3021073 | 0.07552681 | -0.105518 | 19 |
| | G | Weaker Vel. N by N lap outcome vs decode error | linear mixed model | | | | | |
| | | intercept | | 18.338335 | 2.07E-15 | 5.18E-16 | 0.2502252 | 25 |
| | | main effect rewarded vs miss | | 9.5229042 | 3.41E-09 | 8.52E-10 | 0.1912655 | 25 |
| | | main effect strong vs weak adapter | | 7.5796292 | 2.48E-07 | 6.20E-08 | 0.1416184 | 25 |
| | | interaction miss vs weak adapter | | -6.332727 | 5.02E-06 | 1.25E-06 | -0.17101 | 25 |
| | H | Stronger Vel. N by N lap outcome vs decode error | linear mixed model | | | | | |
| | | intercept | | 12.012505 | 2.81E-11 | 7.02E-12 | 0.215729 | 25 |
| | | main effect rewarded vs miss | | 8.9402082 | 1.17E-08 | 2.92E-09 | 0.2363299 | 25 |
| | | main effect strong vs weak adapter | | 6.5115886 | 3.22E-06 | 8.06E-07 | 0.1601262 | 25 |
| | | interaction miss vs weak adapter | | -6.081683 | 9.40E-06 | 2.35E-06 | -0.216151 | 25 |
| S6 | B | subiculum unit count vs P(reward) - chance | Pearson [illegible] | 1.53 | | 0.15 | 0.0037 | 13 |
| | C | lap-lap speed corr. vs P(reward) - chance | Pearson [illegible] | 1.45 | | 0.17 | 0.47 | 13 |
| | D | lap-lap lick corr. vs P(reward) - chance | Pearson [illegible] | 0.43 | | 0.67 | 0.13 | 13 |

| | | | | | | | |
|---|---|---|---|---|---|---|---|
| E | Lap-to-lap speed correlation by adapter group | Wilcoxon | 67 | | 0.23 | | 13 |
| F | Lap-to-lap lick correlation by adapter group | Wilcoxon | 54 | | 0.87 | | 13 |
